# Actin binding controls recruitment of MRTF-A to DNA by its partner transcription factor SRF

**DOI:** 10.64898/2026.12.18.775248

**Authors:** Aleksandra Michrowska, Stephane Mouilleron, Sarah Maslen, Harrison Crask, Irene Rodriguez-Hernandez, Hector Veremis, Roman Fedoryshchak, Francesco Gualdrini, Richard Treisman

## Abstract

The Myocardin-Related Transcription Factors (MRTFs) are G-actin binding transcriptional cofactors that couple the activity of the SRF transcription factor to actin dynamics. G-actin controls MRTF nuclear accumulation by assembling a pentavalent complex on the MRTF-A RPEL domain, binding its three RPEL motifs and their intervening spacers. Here we show that G-actin/RPEL domain interaction also directly inhibits MRTF-A recruitment to SRF target genes. We reconstitute the inhibition *in vitro*, and use G-actin binding studies to reveal that RPEL-domain bound actin also interacts with sequences C-terminal to the RPEL domain. Using AlphaFold3 modelling we identify the eQ helix, within the SRF-interacting region, as mediator of this interaction. We validate the prediction using biolayer interferometry (BLI), hydrogen-deuterium exchange mass spectrometry (HDX-MS), and DNA pulldown assays. We show that eQ helix recruitment is RPEL3-specific, and that the G-actin/RPEL3/eQ interaction nucleates assembly of the pentavalent complex. We construct an MRTF-A mutant that can assemble the pentavalent complex but not recruit the eQ helix, and show its interaction with SRF is less sensitive to G-actin *in vitro* and *in vivo*. Our findings reveal an additional level of MRTF regulation, mediated by a new type of G-actin/MRTF interaction.

## INTRODUCTION

The MRTFs, MRTF-A and MRTF-B, are functionally redundant transcriptional co-activators of the transcription factor SRF ^1,2^. SRF is essential for development and differentiation, controlling dozens of genes involved in muscle development, cytoskeletal regulation, gene regulation and signal transduction ^3,4^. The MRTFs couple SRF activity to signal-induced changes in actin dynamics ^5–7^. They interact with the SRF DNA-binding domain, binding in competition with another SRF cofactor family, the Ras-ERK regulated ternary complex factors (TCFs) ^6,8,9^. MRTF-SRF interaction is mediated by a conserved heptapeptide, and is stabilised by adjacent hydrophobic sequences ^6,9^. The heptapeptide is likely to contribute an additional β strand to the SRF MADS-box β sheet ^6,9^. The same mechanism is used for TCF recruitment by SRF ^10,11^, and the yeast SRF ortholog MCM1 recruits its cofactor MATα2 in a similar way ^12^.

The MRTFs are members of RPEL family of G-actin binding proteins, whose activity is governed by mutually exclusive binding of G-actin and their effectors and regulators ^13–15^. Growth factor-induced depletion of the cellular G-actin pool reduces MRTF/G-actin interaction, promoting MRTF nuclear accumulation and SRF target gene activation ^6,16–18^. The MRTF-A N-terminal regulatory RPEL domain forms a pentavalent complex with G-actin, with actins bound to its three closely-spaced RPEL motifs and their intervening spacers ^19,20^. G-actin binding buries a bipartite NLS, thereby controlling MRTF-A interaction with importin αβ ^14,19^, and is also required for Crm1-dependent MRTF-A nuclear export ^18,21^. MRTF-A mutants that cannot bind actin are therefore constitutively nuclear and active ^6,17^.

While control of subcellular localization is central to MRTF regulation, G-actin also controls their activity is in the nucleus. Freely diffusible G-actin is readily detectable in fibroblast nuclei, and serum stimulation results in depletion of both nuclear and cytoplasmic G-actin pools ^16,22^. Nuclear actin has been implicated in diverse regulatory processes, including mechanosensing, chromosome dynamics, and gene expression ^23–26^. FRET and proximity proteomics have demonstrated direct interaction between nuclear actin and MRTF-A, and activation of nuclear F-actin assembly by mDia family formins can activate MRTF-A ^27^. Moreover, activation of MRTF-SRF target genes requires disruption of the MRTF-actin interaction in addition to MRTF nuclear localisation ^18,26^. However, the mechanism of nuclear MRTF regulation as remained unclear.

Here we show that nuclear G-actin inhibits recruitment of MRTF-A to SRF, thereby directly repressing transcription of MRTF-SRF target genes. We reconstitute the inhibition *in vitro* and show that it involves interaction between the G-actin/RPEL domain complex and the eQ helix, an evolutionarily conserved sequence in the SRF-interaction region. We show that an MRTF-A mutant that retains G-actin binding but is defective in eQ helix recruitment exhibits reduced sensitivity to G-actin *in vivo*. This study thus reveals a new kind of interaction between G-actin and MRTF-A which underpins the nuclear regulation of MRTF-A activity.

## RESULTS

### Actin regulates MRTF recruitment to SRF binding sites

We previously showed that nuclear confinement of MRTF-A in the absence of growth factor signalling does not activate MRTF-SRF target genes, suggesting that nuclear actin inhibits MRTF activity ^18^. To test this directly, we asked whether G-actin can inhibit MRTF-SRF target gene activity following activation by serum stimulation. Cells were serum-stimulated and then treated with the actin-binding drug Latrunculin B (LB), which abruptly increases cellular G-actin levels. MRTF target gene transcription was maximal 15-20’ following serum stimulation and declined thereafter. as assessed by intronic qRT-PCR (Figure 1A). Addition of LB 15 minutes after serum stimulation resulted in the immediate return of transcription to basal levels within 2.5 minutes, even though MRTF-A remained predominantly nuclear (Figure 1A, Figure S1A). G-actin thus inhibits MRTF activity in the nucleus. Conversely, MRTF-SRF target genes remained inactive upon confinement of MRTF-A to the nucleus by Leptomycin B (LMB) treatment, which inhibits MRTF-A nuclear export ^18^, but were activated upon disruption of the G-actin/MRTF-A interaction by the actin-binding drug Cytochalasin D (CD; Figure S1B, S1C).

**Figure 1.**
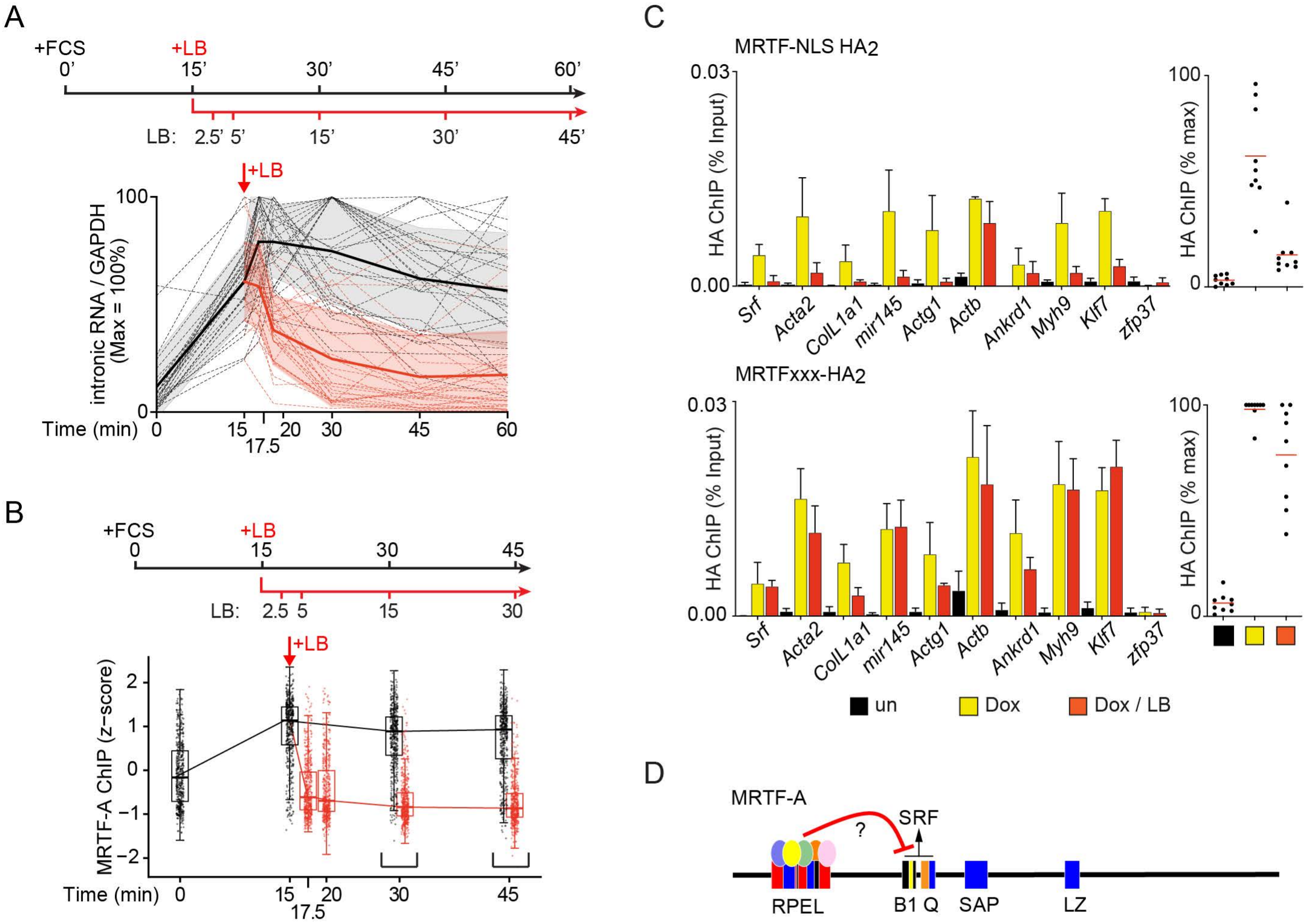
G-actin inhibits MRTF-A recruitment to SRF on DNA. A. Latrunculin B (LB) rapidly inhibits transcription in serum-stimulated cells. NIH3T3 cells were serum-stimulated with or without addition of LB as indicated, and transcription of MRTF-SRF target genes analysed by intronic qRT-PCR. Data are shown as % maximal level. Thick line, mean; shading, SD (n=3); black, +FCS; red, +LB at 15’). Genes analysed were: *Acta2*, *Actb*, *Ankrd1*, *Bok*, *Ctgf*, *Cyr61*, *D4Bwg0951e*, *Dstn*, *Dusp5*, *Klf6*, *Klf7*, *Palld, Pdcl3*, *Pdlim5*, *Pdlim7*, *Rheb*, *Serpine1*, *Slc2a1*, *Srf*, *Thbs1*, *Tpm1*, *Tpm4*, *Vcl*, *Vgll3*, *Zyx*, *Wdr1* (Table S1). B. LB rapidly abolishes MRTF-A recruitment to SRF binding sites in serum-stimulated cells. NIH3T3 cells were serum-stimulated with addition of LB as indicated and analysed by MRTF binding to our previously established set of serum-inducible SRF binding sites ^28^ analysed by ChIPseq. LRT analysis identified 508 binding sites that exhibit significant change according to time and/or treatment condition (Table S2). Boxplot shows the temporal dynamics of MRTF-A binding at the 508 sites. (box edges at 25^th^ and 75^th^ percentiles define the interquartile range (IQR); whiskers extend to the highest/lowest point within 1.5 x IQR). For each site, log2 normalized read counts were averaged across replicates per condition, and then z-scored across conditions. Points show individual sites. Lines join the median z-score over time for each treatment. The 30’ FCS and 15’ FCS + 15’ LB data have been separated for clarity as indicated by the brackets. C. MRTF-NLS-HA_2_ or MRTFxxx-HA_2_ recruitment to MRTF-SRF targets in NIH3T3 cells. Cells were treated or not with doxycycline for 24h to induce MRTF expression, then with LB for 30’ as indicated. ChIP with anti-HA was used to analyse recruitment to the MRTF-A target genes *Acta2, Actb, Actg1, Ankrd1, Col1a1, Klf7, Mir145, Myh9, Srf*. D. G-actin bound to the RPEL domain inhibits SRF interaction. MRTF functional domains are displayed schematically and SRF interaction region is highlighted. RPEL motifs, red; B1 box, black (heptapeptide sequence in yellow); eQ helix, orange; remaining Q-box sequences in blue.

We used ChIP-seq to investigate whether G-actin affects MRTF-A recruitment to SRF on DNA. Using a set of serum-inducible SRF binding sites that we defined previously ^28^, we used the Likelihood Ratio Test to identify 508 SRF binding sites that exhibited significant change in MRTF-A occupancy upon serum stimulation and/or LB treatment (Table S2). As expected, serum stimulation resulted in substantially increased MRTF-A binding after 15 min, which persisted through 45 minutes (Figure 1B). Addition of LB at 15 min resulted in rapid loss of MRTF-A binding, which returned to basal levels within 2.5 minutes (Figure 1B). Transcriptional inhibition by LB thus reflects reduced MRTF-A recruitment to SRF targets in the presence of high levels of G-actin. Consistent with this, although MRTF-A nuclear accumulation was induced in resting cells by Leptomycin B treatment, this induced only weak binding of MRTF-A to MRTF-SRF targets, which was suppressed by LB, but enhanced by CD (Figure S1C). Cellular G-actin thus inhibits recruitment of MRTF-A to SRF sites.

To investigate the role of the MRTF-A RPEL domain in the inhibition of MRTF-SRF interaction, we constructed NIH3T3 cell lines conditionally expressing NLS-tagged MRTF-A (MRTF-NLS), or a MRTF-A xxx (MRTFxxx), a derivative which cannot bind actin (Figure 1C, Figure S1E,F; also called MRTF123-1A^17,18^). Both proteins are constitutively nuclear in unstimulated cells ^18^, and both effectively bound SRF targets, as assessed by ChIP (Figure 1C). Upon LB treatment, however, binding of MRTF-NLS was effectively inhibited, while that of MRTFxxx was unaffected (Figure 1C, Figure S1F). Together, these results show that G-actin regulates recruitment of MRTF-A to SRF, and that this requires the RPEL domain (Figure 1D).

### G-actin inhibits recruitment of MRTF-A to DNA-bound SRF *in vitro*

To determine whether G-actin directly inhibits MRTF-A recruitment to DNA-bound SRF, we reconstituted the interaction using purified components. The recombinant SRF DNA-binding domain (residues 133-222) was bound to a 70bp sequence derived from the c-fos gene immobilised on streptavidin beads, and incubated with MRTF-A(2-404), which includes the RPEL domain and SRF interaction region (hereafter MRTF(2-404); Figure 2A). MRTF(2-404) was efficiently recovered from solution by DNA pulldown, and this was SRF-dependent (Figure 2B; Figure S2A). Titration into the DNA binding reaction of increasing amounts of recombinant human β-actin R62D ^29^, which is monomeric, steadily reduced MRTF(2-404) recovery, and immunoprecipitation of MRTF(2-404) from the pulldown supernatant indicated that this inhibition correlated with G-actin/MRTF-A complex formation (Figure 2B). MRTF(2-404) recovery was also inhibited by purified LB-bound rabbit skeletal muscle α actin, which has virtually identical MRTF-A binding properties (Figure S2B, S2C). In contrast, even at high concentrations, recovery of MRTFxxx was insensitive to G-actin (Figure 2B). Thus G-actin binding to the RPEL domain directly inhibits the interaction of MRTF-A with DNA-bound SRF in the absence of other cellular components.

**Figure 2.**
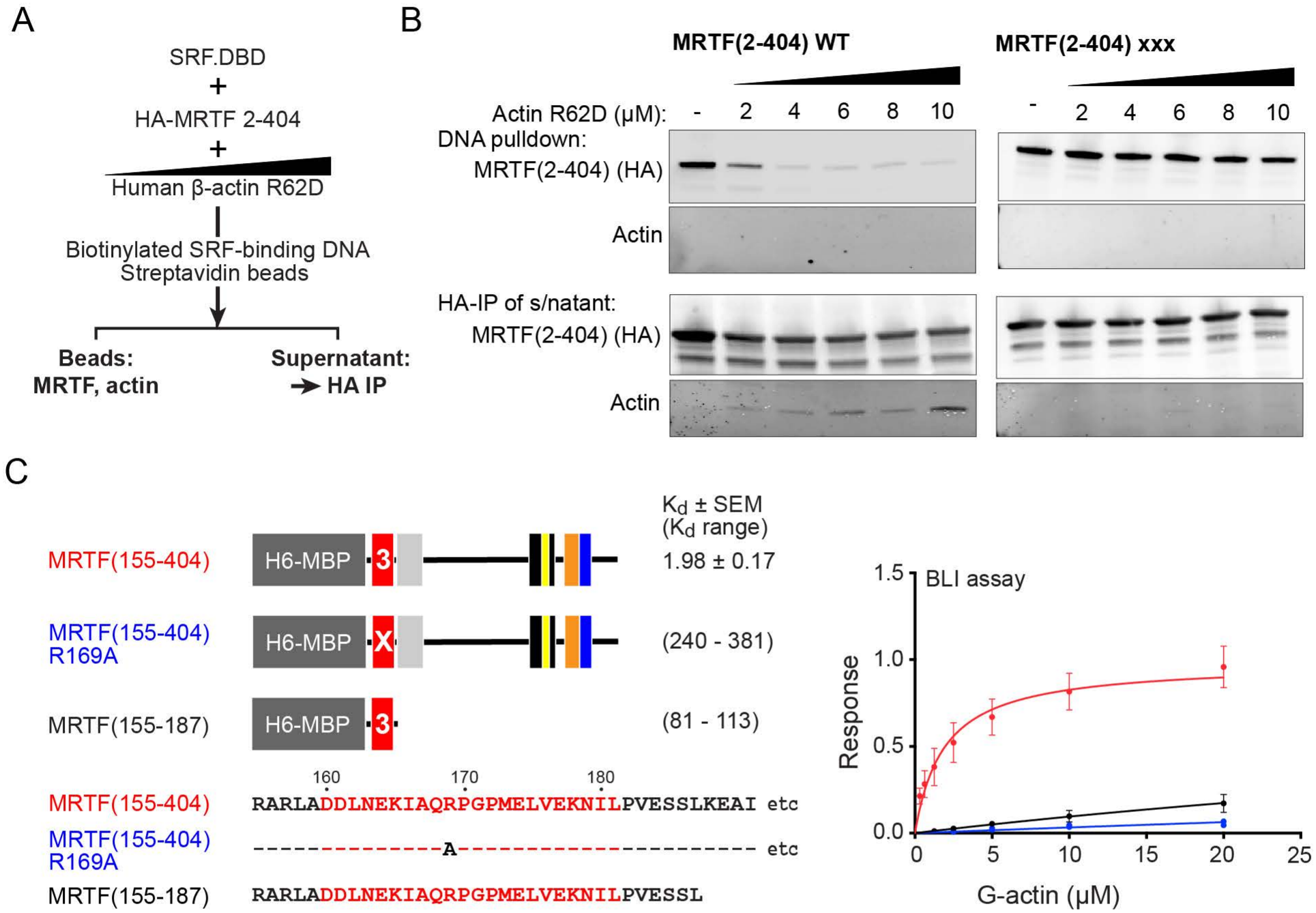
G-actin binding to the MRTF-A RPEL domain inhibits SRF interaction. A. The DNA pulldown assay. For details see Methods. B. DNA pulldown assays with HA-MRTF(2-404) (left) or HA-MRTF(2-404)xxx, which cannot bind actin (right). Recombinant human β-actin R62D was included at the indicated concentrations. Upper panels, protein recovered with the beads; lower panels, anti-HA IP of the pulldown supernatant. C. G-actin binding to the MRTF(155-404) derivatives, expressed as HIS_6_-MBP fusion proteins, analysed by BioLayer Interferometry. MRTF-A sequences are shown schematically: RPEL motifs, red; O box, grey; B1 box, black (heptapeptide sequence in yellow); eQ helix, orange; remaining Q-box sequences in blue. Assays used Latrunculin B-bound rabbit α-actin (LB-actin), which has the same MRTF-A-binding properties as β-actin R62D (see Figure S1B, S1C). K_d_ was calculated by steady state analysis. For low affinity binders that did not reach saturation over the actin concentration range tested, K_d_ is given as an estimated range. Data are mean ± SEM or estimated ranges. MRTF(155-187), n=3; and (155-404), n=6; MRTF(155-404)R169A, n=2.

One way in which inhibition might occur would be direct interaction between G-actin(s) bound to the RPEL domain and sequences within the MRTF-A SRF-interacting region. Such additional interactions might be expected to increase the actin-binding affinity of individual RPEL motifs, as seen in G-actin’s interaction with the RPEL protein ArhGAP12 ^13^. To explore this possibility, we used biolayer interferometry (BLI) to test whether the G-actin binding affinity of RPEL3, which binds actin only weakly on its own ^17^, could be increased by addition of sequences containing the SRF-interacting region. Strikingly, such a protein, MRTF(155-404), bound β-actin R62D with high affinity (K_d_ 1. 98 ± 0.17 μM), some 20-fold higher than that of RPEL3 alone, and remained sensitive to the RPEL3 loss-of-contact mutation R169A (Figure 2C).

### AlphaFold3 prediction of a novel MRTF-A/G-actin complex

The preceding results data show that G-actin inhibits recruitment of MRTF-A to SRF, and that this is likely to involve direct physical interaction between actin and MRTF-A sequences C-terminal to the RPEL domain. To gain insight into this interaction, we used AlphaFold3 (AF3) ^30,31^ to model interactions between human Mg^2+^ATP β-actin and MRTF-A(140-404). All of 100 AF3 models (20 random seeds, 5 diffusion samples) predicted with high confidence an interaction between RPEL3-bound actin and sequences within the classical MRTF Q-box ^9^ (ipTM values 0.87-0.88)(Figure 3A, 3B; Table S3).

**Figure 3.**
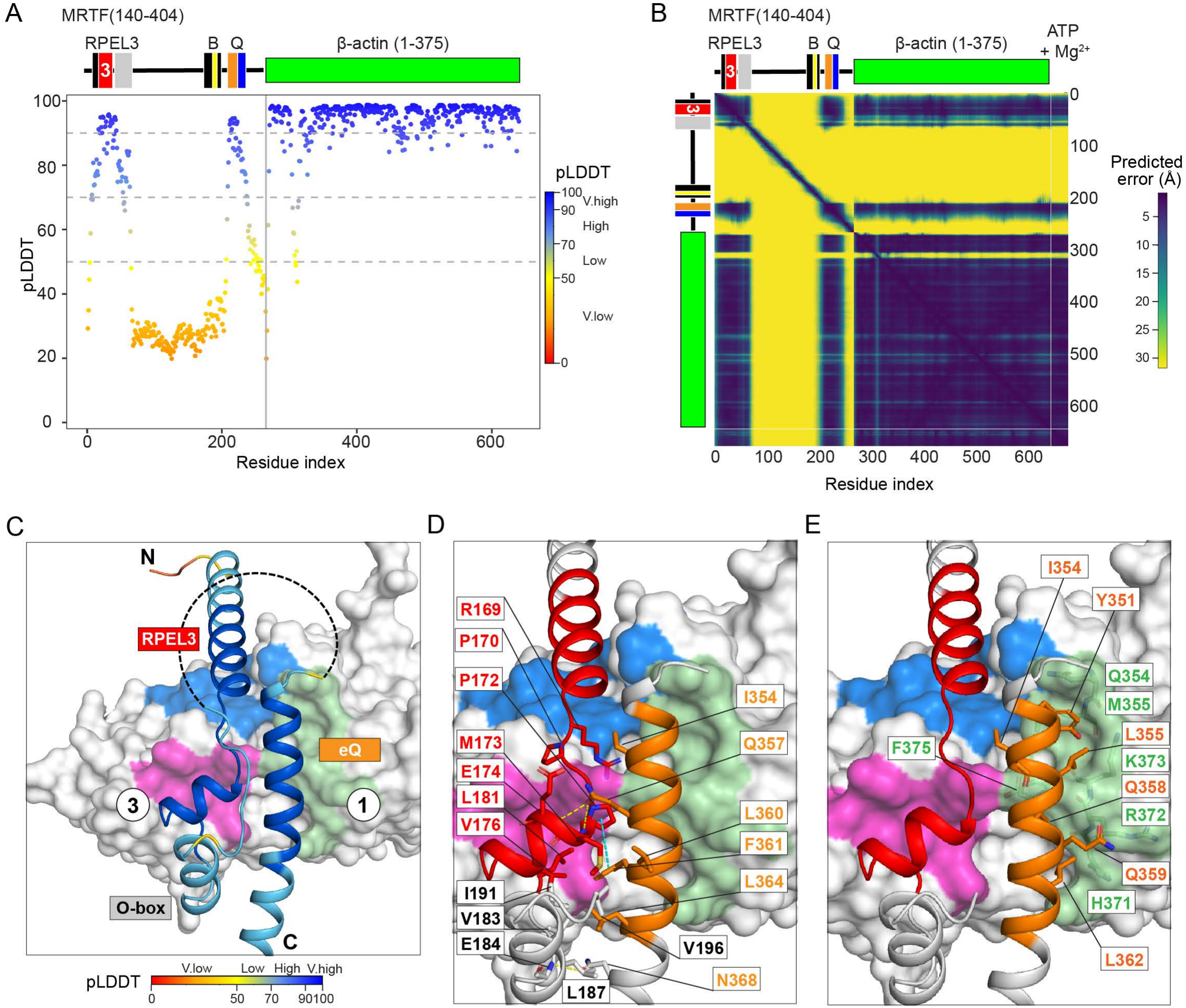
AF3 predicts that G-actin interacts with RPEL3 and Q-box sequences. AlphaFold3 (AF3) prediction of interaction between MRTF-A(140-404) (for residue numbering see EMBL AF532597 ^6^) and human Mg^2+^ATP β-actin (1-375) (Uniprot:P60709). Data is a representative of 100 models (20 random seeds, 5 diffusion samples) (ipTM 0.88), which generated essentially identical structures. See Table S3. A. The two protein sequences are shown in tandem above the pLDDT (predicted Local Distance Difference Test) score. MRTF-A sequences are shown schematically: RPEL motifs, red O box, grey; B1 box, black (heptapeptide sequence in yellow); eQ helix, orange; remaining Q-box sequences in blue. MRTF-A secondary structure is predicted with high confidence, with pLDDT value as follows: RPEL3 (residues 160-181) 91.4; O box (residues 185-210) 63.2; and the eQ helix (residues 351-365), 89.3. Actin local structure is predicted with high confidence (pLDDT >75) apart from the subdomain 2 loop region. B. Predicted aligned error (PAE) analysis of the MRTF(140-404) / β-actin interaction. PAE is error in predicted position of residue (x) when structures are aligned on residue (y), scaled from 1Å (low error, blue) to 30Å (high error, yellow). MRTF-A sequences are shown as in (A). C. Representative AF3 predicted structure. MRTF-A is shown in ribbon representation, coloured according to pLDDT score in (A); the very-low-confidence region linking residues 203 to 346 is shown as a dashed line. Actin is shown as grey surface representation: hydrophobic cleft, blue; ledge, magenta; wall, green. D. eQ contacts in the three-helix bundle. Actin is shown as grey surface representation: hydrophobic cleft, blue; ledge, magenta; wall, green. MRTF-A is shown as ribbon; the low-pLDDT residues 211-346 are omitted. RPEL3, red; O box, grey (residues 197-210 omitted for clarity); conserved eQ helix residues, orange. Bundle residue side chains are shown as sticks. H-bonds, yellow dashes; CH-π interaction, cyan dashes. E. eQ interaction with the actin wall. Actin and MRTF-A are shown as in (D). The MRTF-A eQ and actin side chains involved are shown as sticks.

A representative structure is shown in Figure 3C (ipTM 0.88). At the N-terminus, RPEL3 docks with the actin subdomain 1/3 hydrophobic cleft and ledge in manner identical to that seen in the high-resolution RPEL2/actin crystal structure ^32^ (PDB 2V52) (main-chain RMSD 0.4Å; Figure S3A, S3B). Sequences immediately C-terminal to RPEL3, which we term the O-box, comprise an ordered link to a short helix (residues 185-193) followed by a turn and extension (residues 194-210; Figure 3C). After a very low confidence region, which includes the SRF-interacting B1 heptapeptide ^9^ (residues 211-345), the N-terminal part of a high-confidence alpha-helix makes extensive contacts with both actin subdomain 1 and RPEL3 (Figure 3A-C). We will refer to this sequence, which includes the most evolutionarily conserved part of the classical MRTF Q-box ^9^, as the eQ helix (residues 351-365; Figure S3C).

The central feature of the structure is a three-helix bundle in which the eQ helix packs against RPEL3 helix α2 and the O-box helix (Figure 3D, Figure S3D). The bundle, which contains a hydrophobic core, is stabilised by hydrogen bonding between the Q357^eQ^ side chain and the M173^RPEL3^ and E174^RPEL3^ backbone amides, a canonical CH-π interaction between P172^RPEL3^ and F361^eQ^, and hydrogen bonding between E184^O-box^ with N368^eQ^ (Figure 3D). Two faces of the bundle engage actin, together burying ∼430 Å² of interface area (Figure 3E; Figure S3D,S3E). In addition to the previously described interaction between RPEL3 α2 and the hydrophobic ledge ^20,32^, the eQ helix makes numerous contacts with a second hydrophobic surface on actin subdomain 1, which we term the “wall” (Figure 3E; Figure S3C, S3E). Residues Y351^eQ^ I354^eQ^ L355^eQ^ and L362^eQ^ make hydrophobic contacts with the wall, while Q358^eQ^ engages in hydrogen bonding and Van der Waals interactions (Figure S3E). Accommodation of the bulky eQ helix, particularly Q357^eQ^, between the actin wall and RPEL3 appears to be facilitated by the RPEL3 core sequence GPM ^32^ (see below).

To test whether eQ helix is compatible with assembly of the pentavalent G-actin/RPEL domain complex, we used AF3 to model the complete RPEL domain (MRTF-A residues 2-404) bound to five Mg^2+^ATP β-actins. Of 100 models, 90 (18 of 20 seeds; ipTM up to 0.82) assembled the five actins in a pentavalent architecture matching the previously determined crystal structure ^20^ (PDB 2YJF; Cα RMSD ∼1.3 Å across MRTF-A residues 63-183, ∼2.0 Å across all actins). All 90 of these pentavalent models docked the eQ helix onto the RPEL3 actin similarly to the 1-actin/MRTF(140-404) complex (Figure S3F, Table S3). Recruitment of the eQ helix is thus not only compatible with assembly of the pentavalent complex, but appears specific for RPEL3. This will be considered further below.

### The predicted eQ-helix interactions contribute to G-actin binding affinity

For biochemical validation studies we focussed on the high-confidence actin/MRTF(140-404) AF3 prediction, introducing deletion and predicted loss-of-contact mutations into MRTF(155-404) and evaluating their G-actin binding properties using the BLI assay. First, we examined deletions encompassing regions of similar relative pLDDT score (Figure 4A). Deletion of the O-box resulted in only a 2-fold decrease in affinity, and O-box alanine substitutions decreased affinity only slightly (Figure 4A; Figure S4A). Thus the integrity of the O box is not essential for eQ recruitment (see Discussion). Deletion of the long, very low pLDDT sequences between the O box and the SRF-interacting B1 heptapeptide, as well a larger deletion removing the heptapeptide itself, actually increased G-actin binding affinity 2- to 3-fold (Figure 4A). Direct interaction between the SRF-interacting heptapeptide and G-actin is thus unlikely, consistent with the AF3 prediction.

**Figure 4.**
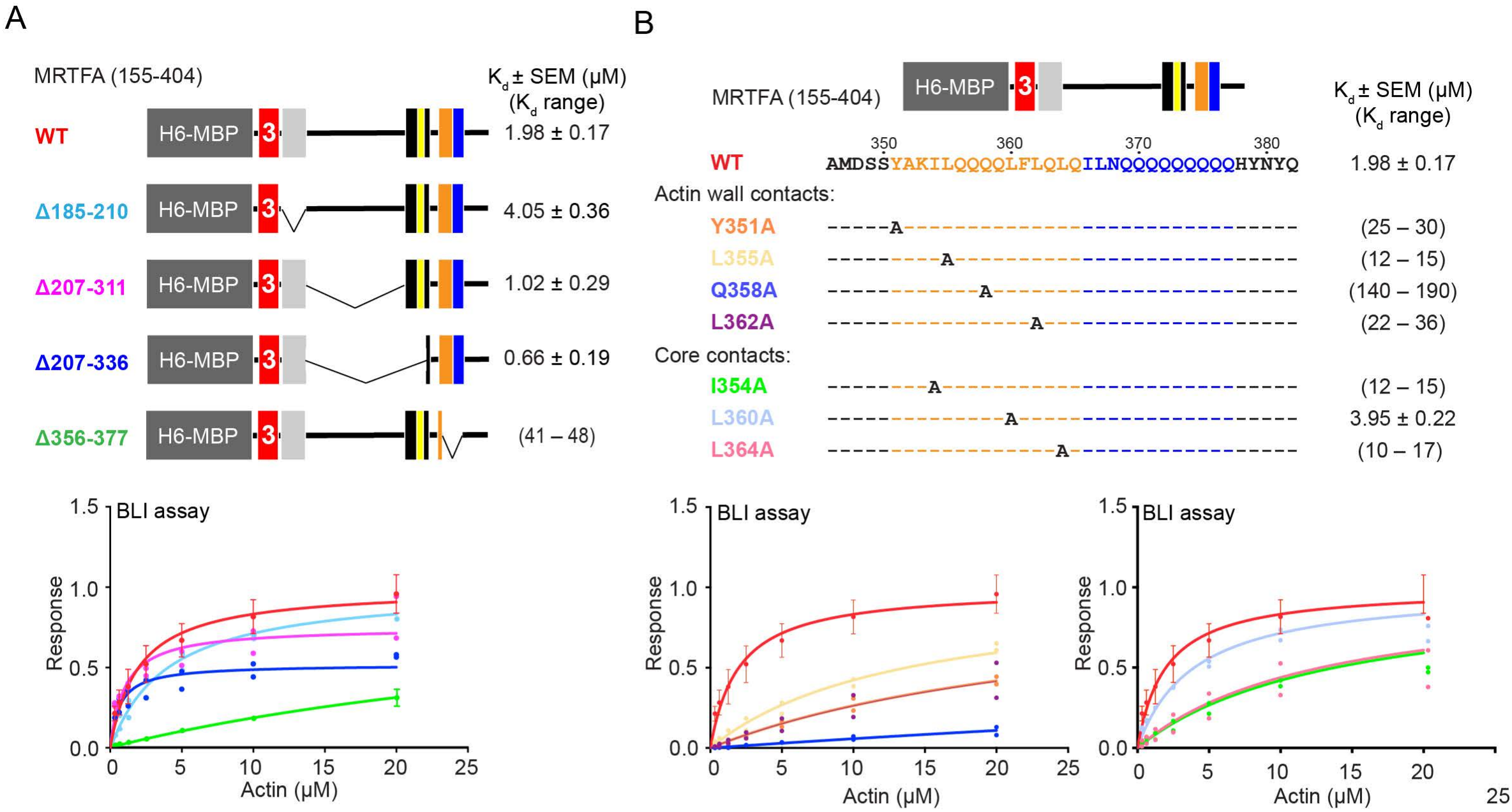
Validation of the AF3 prediction by biolayer interferometry. A. Biolayer Interferometry analysis of G-actin binding to deletion derivatives of MRTF(155-404), expressed as HIS_6_-MBP fusion proteins. MRTF-A sequences are shown schematically: RPEL3, red; O box, grey; B1 box, black (heptapeptide sequence in yellow); eQ helix, orange; remaining Q-box sequences in blue. Assays were done with Latrunculin B rabbit α-actin (LB-actin). K_d_ was calculated by steady state analysis of the response curves shown below and are mean ± SEM, apart from Δ356-377, which did not reach saturation and is given as an estimated range. WT, n=6; Δ207-311, n=2; and Δ207-336, n=2; Δ187-212, n=2; Δ356-377, n=3. B. BLI analysis of LB-actin binding to His_6_-MBP MRTF-A(155-404) eQ helix point mutants, grouped according to interactions. Assays were run and analysed as in (A). Data are mean ± SEM for WT (n=6, as in (A), mean ± half-range for L360A (n=2), and range estimates for all other mutants (n=2).

In contrast, deletion of MRTF(155-404) sequences including the eQ helix (residues 356-377) resulted in a greater than 20-fold decrease in estimated binding affinity (K_d_ range 41-48 µM) (Figure 4A). Interaction with the Q-box region is thus essential for the increased G-actin binding affinity. We used point mutagenesis to assess the significance of predicted interactions between the eQ-helix and either the actin wall or the hydrophobic core. Loss-of-contact alanine substitutions predicted to affect interaction with the actin wall region all reduced binding affinity to some extent, as did loss-of-contact substitutions affecting interaction with the core (Figure 4B). Taken together, these data provide strong support for the functional significance of AF3-predicted interactions between the eQ helix, RPEL3, and the actin wall.

### G-actin binding induces structural changes in the MRTF-A Q box region

To assess interactions between the eQ helix and the fully G-actin bound intact RPEL domain, we used HDX-MS (Hydrogen-deuterium exchange mass spectrometry). HDX-MS measures exchange between protein main-chain amide hydrogens and deuterated water. Since MRTF-A is largely unstructured in solution, and exchange rates are affected by both protein conformation and protein interactions, HDX-MS provides a good approach to analyse G-actin/MRTF-A interaction. MRTF-A derivatives were incubated with deuterated water for various times in the presence or absence of G-actin, digested with pepsin, and deuterium uptake evaluated by mass spectrometry. In pilot experiments we evaluated H-D exchange on MRTF(155-404). G-actin at 1:1 molar ratio not only strongly inhibited deuterium uptake on sequences within RPEL3, but also within the eQ helix sequence, consistent with formation of the predicted G-actin/RPEL3-eQ box complex in solution (Figure S5-1A,B; Table S4). Next, we used HDX-MS analysis of MRTF(2-404) to assess eQ helix interactions with the complete RPEL domain fully loaded with G-actin. In the presence of stoichiometric amounts of G-actin, sequences within the eQ helix again exhibited reduced exchange, consistent with the predicted recruitment of the eQ helix to RPEL3 in the context of the fully loaded G-actin/RPEL domain complex (Figure 5A; Table S4). Stoichiometric amounts of G-actin also reduced exchange across all three RPEL motifs and their intervening spacers; binding to spacer2 was detectable only using very short deuterium exchange times, however, suggesting that this actin binds more weakly (Figure 5B; Table S4), in agreement with the higher temperature factors observed for the S2 actin in the crystal structure ^20^ (see Discussion).

**Figure 5.**
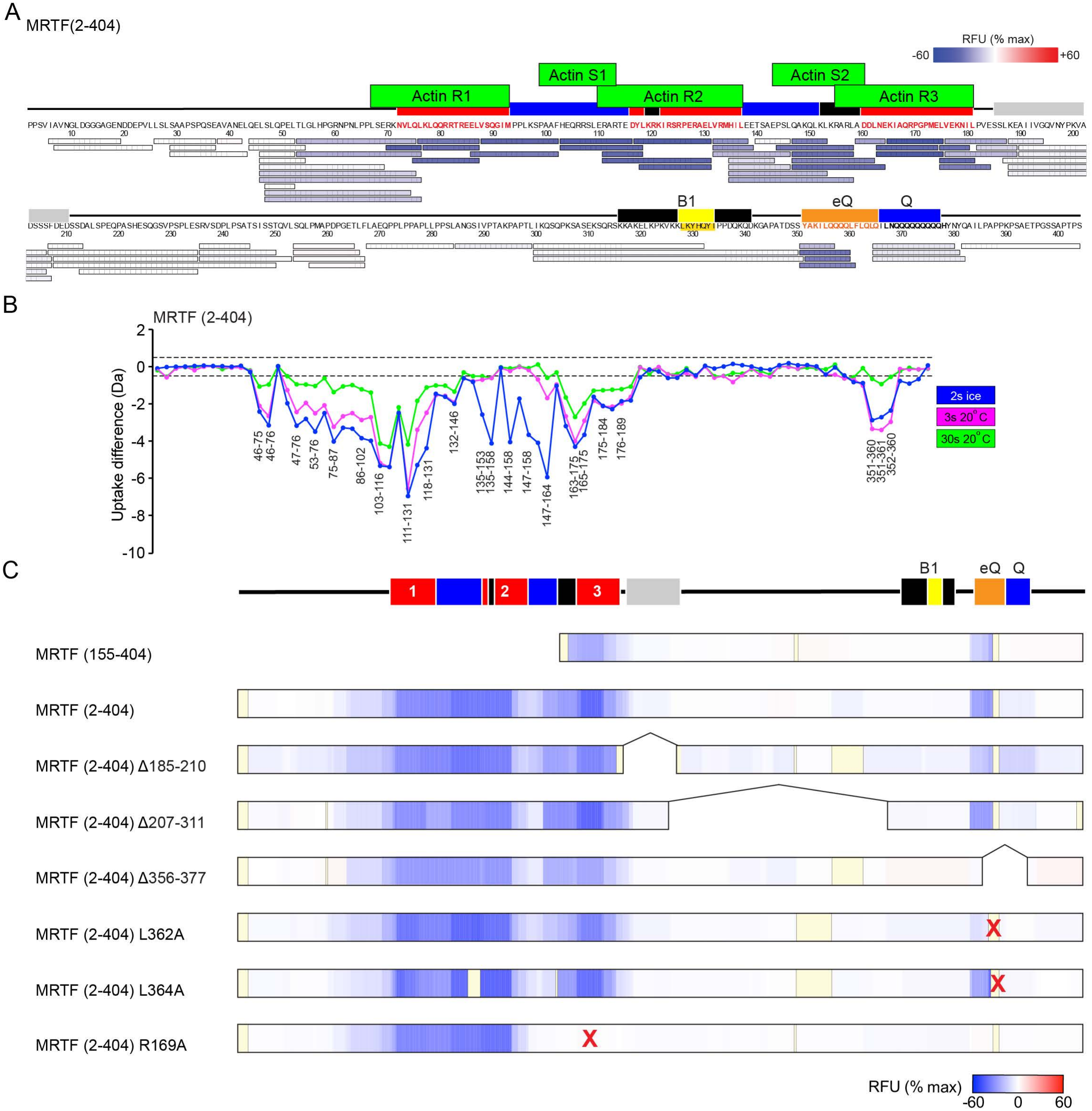
HDX-MS analysis of G-actin MRTF-A interaction. A. Deuterium exchange was carried out on MRTF(2-404) for 2s on ice in the presence or absence of LB-actin at 5:1 Actin:MRTF-A molar ratio. Following pepsin digestion, peptides were analysed by HDX-MS. MRTF(2-404) pepsin peptides are shown, shaded according to their relative fractional deuterium uptake (RFU) in the presence of actin (blue – protection, red – exposure). Peptides detected 84; sequence coverage, 97.8%, average redundancy, 3.39; see also Table S4. MRTF-A is shown schematically above the sequence with RPEL motifs in red, O box in grey, B1 box in black (heptapeptide sequence in yellow), eQ helix in orange, remaining Q-box sequences in blue, and actin-contacted sequences PDB 2YJF, ^20^ in green. B. Difference plot comparing MRTF(2-404) deuterium uptake in the presence or absence of rabbit LB-actin at 5:1 Actin:MRTF-A molar ratio. Deuterium exchange was allowed to occur for various times, and MRTF-A analysed by HDX-MS following digestion with pepsin. Data are the difference in weighted mean deuterium uptake for each MRTF-A peptide in the presence of LB-actin, ordered by N- and then C-terminal residue. Exchange times were 2s on ice (blue), 3s at 20°C (magenta) or 30s at 20°C (green). C. Deuterium exchange was carried out for 2s on ice on the indicated MRTF-A derivatives in the presence or absence of LB-actin at stoichiometric molar ratio (MRTF(2-404), 5:1; MRTF(155-404), 1:1), and analysed as in (A). Relative fractional deuterium uptake (RFU) in the presence of actin was determined for each peptide. Data show average RFU at each residue, across all peptides containing that residue. MRTF-A is shown schematically above the sequence with functional elements as in (A). Yellow shading, no sequence coverage. Red X, position of point mutation.

We then used HDX-MS to investigate which MRTF-A sequences are required for eQ helix recruitment to the fully G-actin bound RPEL domain. Deletion of the O-box (residues 185-210) or the presumed disordered loop region (residues 207-311) did not affect the protection of eQ sequences by actin (Figure 5C, Figure S5-2A,B; Table S4), in agreement with the BLI data. In contrast, eQ helix mutations, or Q-box deletions that compromise G-actin binding affinity to MRTF(155-404) in the BLI assay, also abolished or reduced protection of sequences within the Q box region, but did not affect protection of the RPEL domain itself (Figure 5C, Figure S5-2C,D,E; Table S4). Strikingly, however, R169A, which prevents actin binding to RPEL3, abolished protection both of eQ and RPEL3 sequences but did not affect loading of the RPEL1-spacer1-RPEL2 actins (Figure 5C, Figure S5-2F; Table S4). These results provide strong support for the AF3 prediction, and suggest that eQ recruitment is specific to RPEL3.

### G-actin inhibition of MRTF-A/SRF interaction requires eQ helix recruitment

The HDX-MS data suggest that RPEL3 contains specific elements required for eQ helix recruitment. Consistent with this, derivatives of MRTF(155-404) in which RPEL3 is replaced by RPEL1 or RPEL2 exhibited greater than 10-fold reductions in G-actin binding affinity in BLI experiments (Figure S6-1A). To identify residues responsible for RPEL3-specificity, we focussed on the RPEL3 core 171GPM173, which is predicted to make intimate contact with the eQ helix (see Figure 3D). Substitution of core residues by the corresponding residues from RPEL2 (E127^RPEL2^, R1298^RPEL2^ or A129^RPEL2^), either singly or in combination, decreased G-actin binding affinity to MRTF(155-404) by more than 10-fold, as did glutamate substitution of M173^RPEL3^ (Figure 6A). In contrast, in the context of the isolated RPEL3 motif, both the (G171E-P172R)^RPEL3^ and (G171E-P172R-M173A)^RPEL3^ substitutions substantially increased G-actin binding affinity as measured by BLI (GP-ER and GPM-ERA mutants, Figure S6-1B) ^32^. These observations suggest a model in which although the sequence changes required to accommodate the eQ helix lower the affinity of the isolated RPEL3 for G-actin, this is more than compensated for by the additional eQ helix/G-actin interactions in the composite RPEL3-eQ/G-actin complex ^32^ (see Discussion).

**Figure 6.**
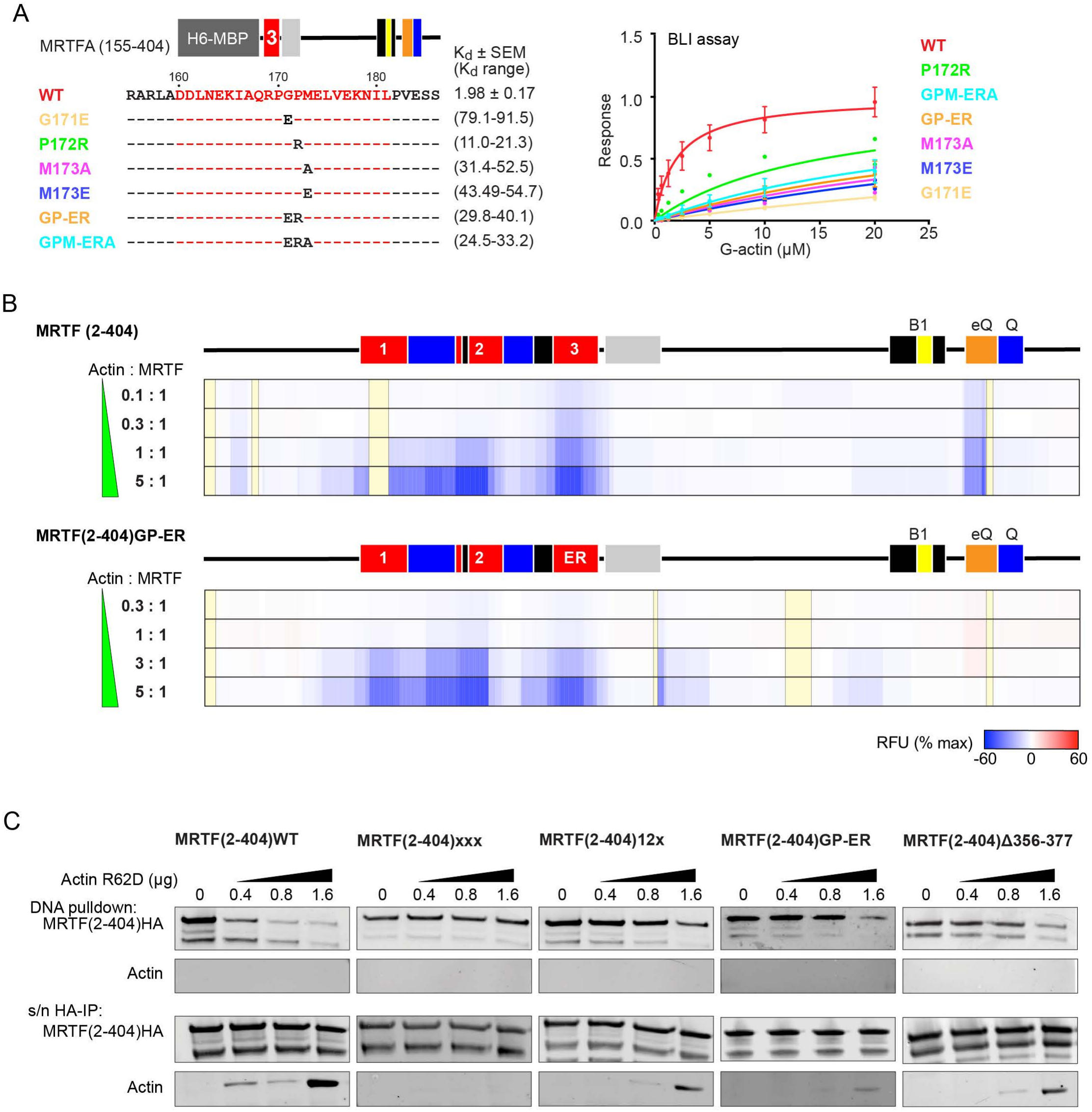
eQ helix recruitment is specific to RPEL3. A. Biolayer Interferometry analysis of G-actin binding to RPEL3 point mutant derivatives of MRTF(155-404), expressed as HIS_6_-MBP fusion proteins. Assays were done with LB-actin. MRTF-A is shown schematically above each sequence with RPEL motifs in red, O box in grey, B1 box in black (heptapeptide sequence in yellow), eQ helix in orange, remaining Q-box sequences in blue. Response curves are right. Data are mean ± SEM or estimated range. MRTF(155-404) WT, n=6; G171E, n=2; P172R, n=2; M173A, n=2; M173E, n=2; GP171/172ER, n=3; GPM171/172/173ERA, n=3). The large effect of the M360^RPEL3^ point mutants may reflect its interactions with multiple hydrophobic core residues, including L360^eQ^ and V196^O-box^ (compare Figure 3D, 4B; Figure S4A). B. Deuterium exchange was carried out for 2s on ice on MRTF(2-404)WT or MRTF(2-404)GP-ER or in the presence or absence of increasing amounts of LB-actin as indicated. Following pepsin digestion, peptides were analysed by HDX-MS, and relative fractional deuterium uptake (RFU) in the presence of actin determined for each peptide. Data show average RFU at each residue, across all peptides containing that residue. Peptides are shown in Figure S6-2; see also Table S5. MRTF-A sequences are shown schematically as in (A), with actin-contacted sequences in green (PDB 2YJF, ^20^). Yellow shading, no sequence coverage. C. DNA pulldown assays with HA-MRTF(2-404) and its mutant derivatives, performed in the presence of the indicated concentrations of recombinant human β-actin R62D. Upper panels, protein recovered with the DNA beads; lower panels, anti-HA IP of the pulldown supernatant.

The data presented above suggest that in the context of the intact RPEL domain, the GP-ER mutation may uncouple recruitment of the eQ helix from G-actin binding to RPEL3, and might thereby relieve actin-dependent inhibition of DNA binding. Indeed, AF3 modelling predicted that the GP-ER mutation completely abolishes recruitment of the eQ helix to RPEL3-bound G-actin in both MRTF(140-404) and MRTF(2-404) (Figure S6-1C,D; Table S3). We investigated this issue directly using HDX-MS. Since the GP-ER mutation increases the affinity of the isolated RPEL3 for G-actin ^32^, we used titration experiments to assess whether actin loads in a preferred order. Titration of LB-actin onto wildtype MRTF(2-404) initially resulted in protection of both RPEL3 and eQ box sequences, with the RPEL1 and RPEL2 sequences becoming protected only at high actin concentrations (Figure 6B, Figure S6-2A; Table S5). In contrast, although titration of LB-actin onto MRTF(2-404)GP-ER increased protection of all actin binding sites within the RPEL domain, this occurred in no preferred order, and was not accompanied by protection of the eQ sequences (Figure 6B, Figure S6-2B; Table S5). Thus, the GP-ER mutation still allows full G-actin loading onto the RPEL domain, but without recruitment of the eQ-helix.

We used the SRF-mediated DNA pulldown assay to investigate the role of eQ helix recruitment by RPEL3-bound G-actin in control of MRTF-A/SRF interaction. As shown above, interaction of MRTF(2-404)xxx, which cannot bind G-actin, with SRF was insensitive to G-actin (Figure 6C). MRTF(2-404)12x, in which the loss-of-contact mutation R169A abolishes binding of G-actin to RPEL3 and recruitment of the eQ helix, was also substantially impaired in its sensitivity to G-actin, correlating with its reduced ability to co-immunoprecipitate with actin (Figure 6C). Similar results were obtained using MRTF(2-404)GP-ER and MRTF(2-404)Δ356-377, both of which abolish eQ helix recruitment but allow binding of G-actin to RPEL3 (Figure 6C). These data establish that recruitment of the Q box by RPEL3-bound actin is required for effective inhibition of MRTF-A recruitment to SRF.

### G-actin control of MRTF-A/SRF interaction *in vivo* requires eQ helix recruitment

Since the GP-ER mutant remains able to form the pentavalent G-actin/RPEL domain but cannot inhibit SRF interaction, we tested the effect of G-actin on its recruitment to SRF *in vivo*. Using CRISPR-Cas9 editing, we generated NIH3T3 cell lines which lack *Mrtfb* and retain either only a single wildtype or GP-ER mutant *Mrtfa* allele (MRTF(A^WT^) or MRTF(A^GPER^) cells) or both wildtype *Mrtfa* alleles (MRTF(AA) cells) (Figure 7A, Figure S7A-D). In all cell lines, MRTF-A nuclear accumulation was induced by serum stimulation, although levels of nuclear MRTF-A in resting MRTF(A^WT^) and MRTF(A^GPER^) cells, which contain only a single *Mrtfa* allele, appeared somewhat elevated (Figure S7D).

**Figure 7.**
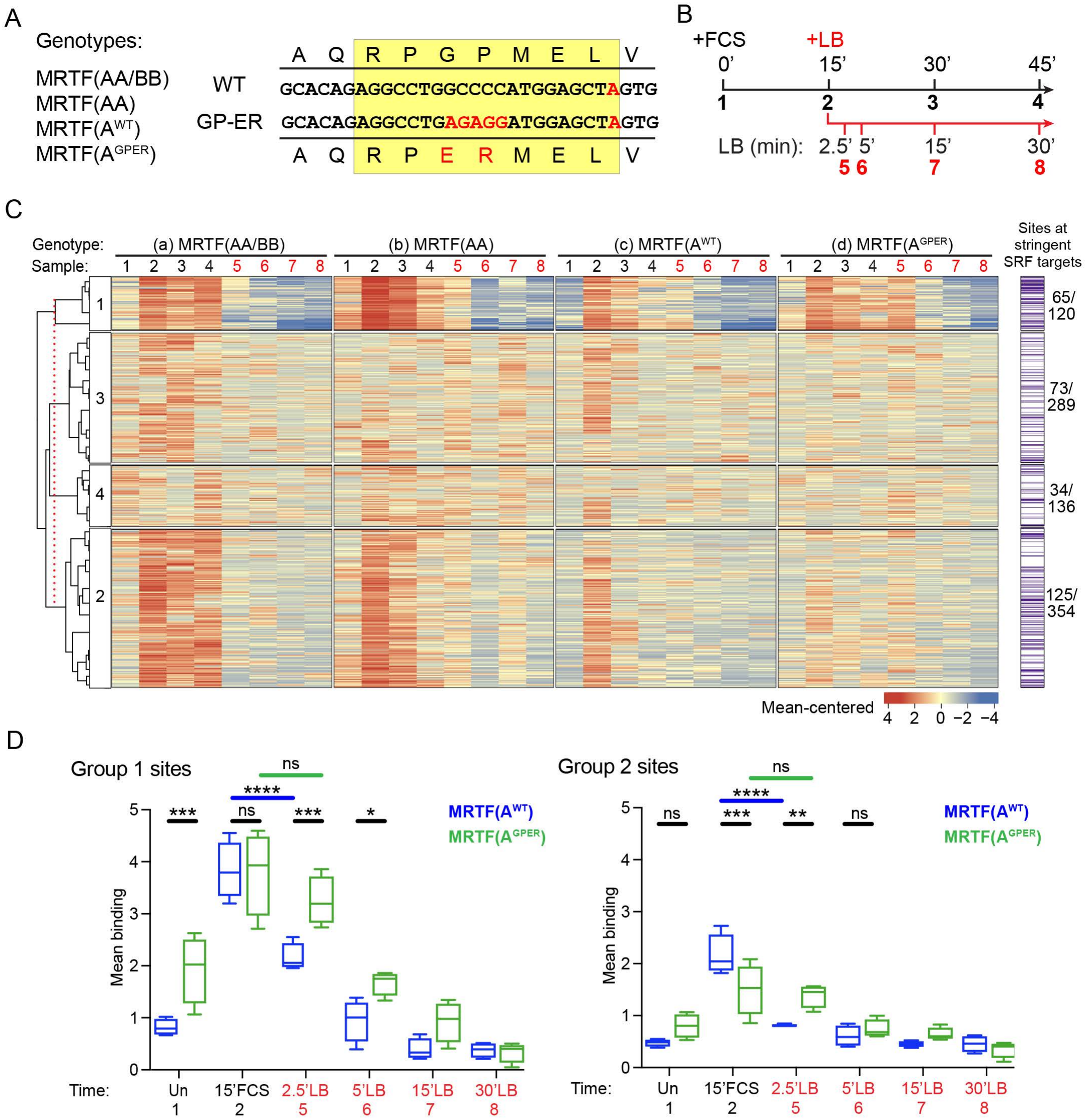
MRTF-A regulation by G-actin is dependent on eQ helix recruitment. A. Sequence edits to introduce the GP-ER mutation into RPEL3 genomic DNA to create the NIH3T3 cell lines MRTF(AA), (*Mrtfb*^-/-^); MRTF(A^WT^), (*Mrtfa*^+/-^*Mrtfb*^-/-^); MRTF(A^GPER^), (*Mrtfa*^GPER/-^*Mrtfb*^-/-^) (see Figure S7A, S7B; Materials and Methods). B. Cell treatment protocol. Unedited cells and the three edited cell lines were stimulated with 15% serum, with or without subsequent treatment with LB 15 minutes later. C. MRTF-A ChIP-seq analysis of NIH3T3 cell lines MRTF(AA/BB) (unedited); MRTF(AA), (*Mrtfb*^-/-^); MRTF(A^WT^), (*Mrtfa*^+/-^*Mrtfb*^-/-^); MRTF(A^GPER^), (*Mrtfa*^GPER/-^*Mrtfb*^-/-^), treated as in (B). MRTF-A recruitment to our previously defined set of 1787 serum-inducible SRF binding sites was determined by ChIP-seq, using anti-MRTF-A(447-784). Heatmap shows 899 serum-inducible SRF binding sites ^28^ that exhibit significant time-dependent binding across samples, grouped by k-means clustering (Table S2). Data are relative mean-centered MRTF-A ChIPseq signal across all samples, DESeq2 likelihood ratio testing, adjusted p-value < 0.05. The number of sites per cluster is given at left. Column at right indicates sites associated with the stringent set of MRTF-SRF target genes ^28^ as a proportion of the total number of sites in that cluster. This analysis identified 448 of the 508 sites identified by analysis of the unedited cells alone (Figure 1B); of these 101, 230, 89 and 28 were found in groups 1-4 respectively (Table S2). D. Sensitivity of group 1 and 2 SRF sites to LB treatment in MRTF(A^WT^) and MRTF(A^GPER^) cells treated as in (B). Two-way Anova analysis with Tukey’s multiple comparisons was performed to compare different conditions within and between genotypes.

To analyse the effect of increased G-actin levels on MRTF-A recruitment to SRF sites, all the cell lines were subjected to the serum stimulation / LB treatment protocol presented in Figure 1, in parallel with unedited NIH3T3 cells (hereafter MRTF(AA/BB) cells) (Figure 7B). Cells were stimulated with 15% FCS, LB added 15’ later to depolymerise F-actin and increase G-actin, and recruitment of MRTF-A to serum-inducible NIH3T3 SRF binding sites ^28^ analysed by MRTF-A ChIP-seq. Differential binding analysis with likelihood ratio testing across all genotypes was used to identify 899 SRF sites that showed significant time- and/or treatment-dependent changes (Table S2). These binding sites, which included 448 of the 508 SRF binding sites identified by analysis of wildtype MRTF(AA/BB) cells, were associated with a substantial proportion of the genes we previously defined as stringent MRTF-SRF target genes (230 / 683) ^28^ (Table S2).

Using *k*-means clustering, we grouped the SRF sites into four kinetic clusters according to their mean-centred MRTF-A ChIP-seq signal (Figure 7C, Figure S7E). In unedited MRTF(AA/BB) cells, Group 1 and 2 sites both showed substantial induction of MRTF-A binding following serum stimulation, which persisted across the time course; following LB addition at 15’ MRTF-A binding declined precipitately, returning to basal level within 2.5 minutes (Figure 7C(a)). Sites in groups 3 and 4 exhibited less well-defined behaviour, possibly reflecting high background in the ChIP signal, and were not examined further. Group 1 and group 2 sites were distinguished by their behaviour in MRTF(AA) cells: although both groups remained acutely sensitive to LB treatment, inactivation of *Mrtfb* led to increased MRTF-A binding at group 1 but not group 2 genes (Figure 7C(a,b)). This differential response may reflect differences in dimerization properties of the two MRTFs, and/or the differential ability of SRF sites to recruit the TCFs or other transcription factors.

In MRTF(A^WT^) cells, which contain only a single intact *Mrtfa* gene, both basal and induced levels of MRTF-A binding to group 1/2 sites were reduced compared to MRTF(AA) cells, but remained acutely sensitive to LB (Figure 7C(b,c)). By contrast, MRTF(A^GPER^) mutant cells exhibited elevated basal levels of MRTF-A binding at group 1/2 sites compared to MRTF(A^WT^) cells (Figure 7C(c,d), 7D). Although MRTF-A binding remained inducible by serum stimulation in MRTF(A^GPER^) cells, binding was significantly less sensitive to LB treatment, returning to basal levels more slowly than in MRTF(A^WT^) cells (Figure 7C(c,d), 7D). These results are consistent with the effect of the GP-ER mutation on MRTF-SRF interaction seen *in vitro*, and support a model in which eQ helix recruitment to G-actin/RPEL domain complex is instrumental in the control of MRTF-SRF interaction by nuclear actin *in vivo*.

## DISCUSSION

We previously showed that confinement of MRTF-A to the nucleus is not sufficient to activate transcription of SRF targets unless its interaction with G-actin is disrupted by mitogen stimulation or certain actin-binding drugs ^18^. Here we show that this nuclear MRTF-A regulation at least in part reflects the ability of nuclear G-actin to control of recruitment of MRTF-A to DNA-bound SRF. We found that treatment of serum-stimulated cells with Latrunculin B (LB), which abruptly increases cellular G-actin concentration, causes cessation of transcription within minutes, accompanied by dissociation of MRTF-A from SRF at target genes. Inhibition requires the integrity of the MRTF-A RPEL domain. This inhibitory interaction can be recapitulated *in vitro*, using recombinant monomeric derivatives of MRTF-A, the isolated SRF DNA-binding domain, and purified actin, demonstrating that it does not require other cellular factors. Inhibition involves previously unidentified interactions between G-actin bound to its regulatory RPEL domain and the eQ helix, an evolutionarily conserved sequence in the SRF-interacting region. G-actin thus acts at two levels to regulate MRTF-A activity: it controls MRTF-A nuclear accumulation by regulating interaction with importin αβ and promoting Crm1-dependent nuclear export, and directly regulates target gene transcription by controlling MRTF-A recruitment to SRF.

We used AF3 to model interactions between the actin-bound RPEL domain and the MRTF-SRF interaction region, and validated the prediction using biolayer interferometry, HDX-MS, and MRTF-A/SRF DNA pulldown assays. We show the C-terminal RPEL motif, RPEL3, acts together with the eQ helix, an evolutionarily conserved element within the classical MRTF Q-box ^9^, to create a high-affinity composite G-actin binding site which nucleates formation of the pentavalent G-actin/RPEL domain complex. At the heart of this structure lies a 3-helix bundle with a hydrophobic core, comprising sequences from RPEL3, its neighbouring sequence, which we term the O-box, and the eQ helix. G-actin binding studies indicate that the RPEL3 and eQ helix are critical for actin binding, but the O box makes little contribution, and unlike the eQ helix, is not evolutionarily conserved. The eQ helix makes extensive, predominantly hydrophobic, contacts with an extensive surface on actin subdomain 1 which we term the “wall”, as well as with the core of RPEL3. As a result, the G-actin binding affinity of the composite RPEL3-eQ interaction is more than 10-fold greater than that of RPEL3 alone, which binds G-actin only weakly ^17,32^. The simultaneous interaction of RPEL3-eQ with the actin subdomain 1 wall and its subdomain 3 ledge are reminiscent of those seen in profilin-actin complexes ^33,34^. It will be interesting to determine whether like profilin, RPEL3-eQ interaction can affect actin nucleotide binding status and conformation. A composite RPEL-actin interaction is also seen in ArhGAP12, in which G-actin binding to a single RPEL motif is enhanced by additional interactions between the ArhGAP12 GAP domain and a hydrophobic niche in the actin subdomain 1/3 interface ^13^.

The AF3 modelling predicts that recruitment of the eQ helix is specific for RPEL3, and RPEL motif substitution experiments confirmed that this is largely due to its atypical core element 171GPM173. RPEL3 binds G-actin only weakly on its own ^32^, but the present data show that recruitment of the eQ helix increases binding affinity by some 10-fold. Moreover, RPEL3 mutations that improve its autonomous G-actin binding affinity correspondingly impair its ability to recruit the eQ helix, as judged by HDX-MS. The low autonomous binding affinity of RPEL3 thus appears to be a consequence of the sequence changes necessary for it to accommodate the bulky eQ helix between it and the actin wall.

The low-affinity RPEL3 sequence and eQ helix are conserved in MRTF-B, and in other MRTF proteins from humans to arthropods, so it is highly likely that DNA binding inhibition by G-actin is a conserved feature of MRTF regulation. Intriguingly, the RPEL3 and eQ sequences are also conserved in Myocardin, the founding member of MRTF family ^9^. Myocardin has previously been thought to be largely refractory to actin regulation, owing to its predominantly nuclear localisation and low-affinity RPEL1 and RPEL2 motifs, but its RPEL3 can nevertheless substitute for that of MRTF-A ^4,17^. We speculate that Myocardin-SRF interaction may also be sensitive to G-actin, but at high actin concentrations, perhaps reflecting its role in muscle cells, where free G-actin levels may be greater.

Recruitment of the eQ helix by RPEL3 is essential for inhibition of MRTF-SRF interaction by G-actin, as demonstrated using the DNA pulldown assay. In this assay, the interaction of MRTF-A with G-actin and SRF appears mutually exclusive, suggesting that effective inhibition of MRTF-SRF interaction requires assembly of the complete pentavalent G-actin/RPEL domain/eQ complex. We exploited the specific recruitment of the eQ helix by RPEL3 to construct MRTF-A GP-ER, an MRTF-A derivative which retains G-actin binding to RPEL3, but which is defective in eQ-helix recruitment. The interaction of MRTF-A GP-ER with SRF is less sensitive to G-actin, both in the pulldown assay, and as assessed by ChIPseq in genetically engineered NIH3T3 cells. Taken together our results show that G-actin controls recruitment of MRTF-A to DNA-bound SRF both *in vitro* and *in vivo*.

Why should recruitment of the eQ helix inhibit SRF interaction? The structure of the MRTF-A/SRF complex has not been determined, but biochemical studies have shown that the conserved MRTF-A heptapeptide LKYHQYI (residues 328-334) is necessary and sufficient for interaction with SRF, while sequences including the eQ helix (residues 355-367) potentiate MRTF-A binding affinity (Figure 8A)^9^. We used AF3 to model the complex (Figure 8B,C; Figure S8A; Table S3). As expected, AF3 placed the conserved heptapeptide as an additional parallel β-strand on the SRF β-strand platform, similar to other MADS-box transcription factor complexes (Figure 8B, Figure S8B) ^10–12^. AF3 also predicted interactions between multiple eQ helix residues, including those involved in its recruitment to the G-actin/RPEL3-eQ complex, and the SRF DBD coil-αII helix region, albeit with lower confidence (Figure 8C). Substitutions and deletions in the same region all significantly impair MRTF-SRF interaction on DNA ^9^. Since the eQ helix is an integral part of the G-actin/RPEL3-eQ complex that nucleates loading of G-actin onto the RPEL domain, formation of the RPEL-actin complex will be incompatible with effective MRTF-SRF interaction.

**Figure 8.**
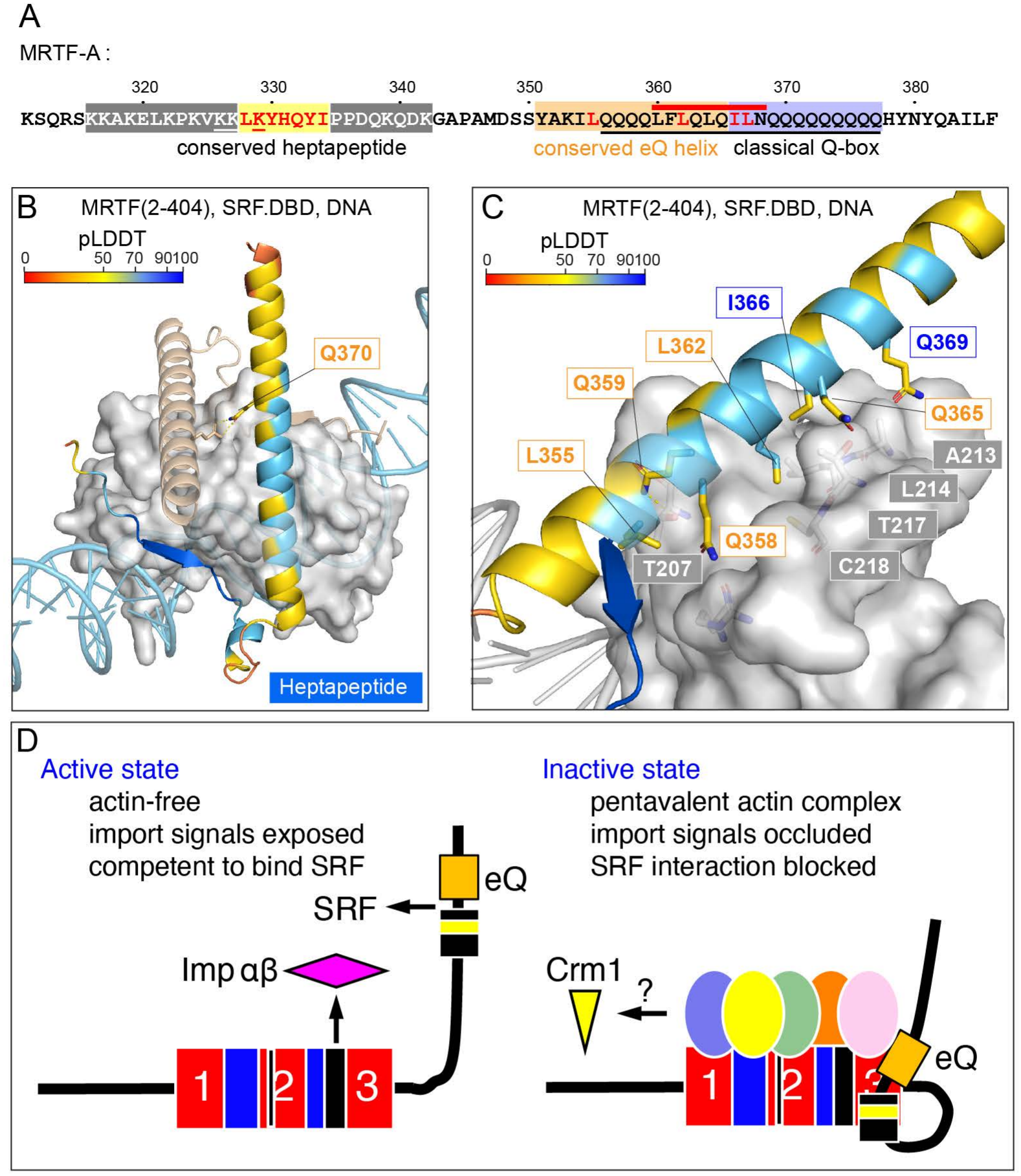
Regulation of MRTF-SRF interaction by G-actin. A. Sequence of mouse MRTF-A SRF-interaction region with B1 box in black (heptapeptide sequence in yellow), eQ helix in orange, remaining Q-box sequences in blue. Red highlights indicate the conserved heptapeptide necessary and sufficient for SRF interaction, and the eQ helix residues where alanine substitution or deletion impairs MRTF-A-SRF interaction ^9^. Critical NLS Lysine residues in B1 ^9^ are underlined. B. AF3 prediction of interaction between MRTF-A, SRF, and DNA. Modelling included 2 copies of MRTF(2-404) the SRF DNA-binding domain (residues 132-222 dimer), and 70bp SRF-specific DNA (see Figure S8A; Table S3). For clarity only MRTF-A residues 318-384 are shown, one copy coloured according to pLDDT, the other in pale orange. SRF.DBD is in grey surface representation. MRTF-A residues necessary and sufficient for interaction with SRF appear as a high-confidence β strand added parallel to the SRF.DBD β strand platform. C. AF3-predicted interactions between the eQ helix region and the SRF.DBD. For clarity only one MRTF-A(2-404) moiety is shown. MRTF-A residues are in ribbon representation, coloured according to pLDDT; SRF.DBD is in grey surface representation, with potential MRTF-A contact residues shown as sticks. D. Revised model for MRTF regulation by G-actin. We propose that MRTF exists in two states, a free active state (left) or an inhibited actin-bound state (right). The HDX-MS data shows that G-actin loads first to RPEL3. The absence of actin on MRTF recovered by DNA pulldown suggests that inhibition of MRTF-SRF interaction requires assembly of the full pentavalent G-actin/MRTF complex. In resting cells G-actin concentrations are such that MRTF can readily access both states and cytoplasmic location predominates, and any MRTF-SRF interaction in the nucleus is inhibited; in stimulated cells low G-actin levels promote MRTF nuclear accumulation and interaction with SRF.

Our results necessitate revision of our model of MRTF regulation by actin (Figure 8D) ^17,20^. The data presented here show that the G-actin/RPEL domain/eQ complex occludes sequences required for MRTF-SRF interaction, thereby inhibiting MRTF-A activity in the nucleus, in addition to controlling access of importin αβ to the NLS embedded within the RPEL domain. A second NLS element is associated with the SRF interaction region ^6,9^ (Figure 8A), and formation of the G-actin/RPEL domain/eQ complex is also likely to occlude this sequence (Figure 8D). We previously proposed that formation of the pentavalent G-actin/MRTF-A complex is nucleated by formation of a trivalent RPEL1-spacer1-RPEL2 complex, with the spacer2 and RPEL3 actins loading only at higher concentrations ^17,20^. The model was based on the crystallization of the trivalent complex, and the low G-actin binding affinity of the isolated RPEL3. In contrast, we have now shown that G-actin loading is nucleated by the high-affinity RPEL3-eQ site, with the other RPELs and the spacers only loading at higher concentrations, although formation of the trivalent complex was detectable upon inactivation of RPEL3. The critical role of the RPEL3-eQ G-actin binding site in assembly of the pentavalent G-actin/MRTF-A complex provides a satisfying explanation for our previous finding that it is RPEL3 mutations that have the most severe effect on MRTF-A cellular localization ^17^. The HDX-MS data also indicate that the spacer2 actin is bound least stably in solution, consistent with the higher temperature factors/observed for this actin in the pentavalent actin/MRTF-A crystals ^20^. We propose that it is binding of the spacer2 actin that is limiting for assembly of the full pentavalent G-actin/MRTF-A complex *in vivo*. In sum, our experiments have revealed a new role for G-actin in MRTF regulation, and characterised a novel mode of G-actin protein interaction.

## ACKNOWLEDGEMENTS

We thank lab members, Michael Way, David Bentley and Sebastian Guettler for helpful discussions and comments on the manuscript; Laura Massino and Simone Kunzelmann (Crick Structural Biology STP) for assistance with BLI set-up and analysis; Mark Skehel for helpful discussions and advice on HDX-MS; Miroslav Mladenov (Way lab) and Vangelis Christodoulou (Crick Structural Biology STP) for help with insect cell culture; Michael Way and for providing the insect cell β-actin plasmid.

This work was supported by the Francis Crick Institute, which receives its core funding from Cancer Research UK (CC2102), the UK Medical Research Council (CC2102), and the Wellcome Trust (CC2102). This research was funded in whole, or in part, by the Wellcome Trust CC2102. For the purpose of Open Access, the author has applied a CC BY public copyright licence to any Author Accepted Manuscript version arising from this submission. The authors declare that they have no conflicts of interest.

## AUTHOR CONTRIBUTIONS

AM Experimental design, protein production, biochemical analysis, AF2 and AF3 modelling, NIH3T3 cell line generation. Wrote the paper with RT.

SMo Biophysics, protein production, analysis SMa HDX-MS experiments, data processing

FG Gene expression assays, DNAP assays.ChIP analysis HV ChIP analysis

IRH ChIP-seq data analysis

HFC Recombinant β-actin expression, NIH3T3 cell line generation RF Initial AF2 modelling and interpretation

RT Conceived the project, designed experiments, wrote the paper with AM.

## METHODS

### Plasmids

MRTF-A derivatives were expressed using pET-His6-MBP-ASN10-TEV (1C) (gift from Scott Gardia, Addgene plasmid # 29654; http://n2t.net/addgene:29654; RRID: Addgene_29654). For use in DNA pulldown assays, the HA-tag was added after TEV site creating pET-His6-MBP-ASN10-TEV-HA. The SRF DNA-binding domain (residues 132-223) was expressed in pET-41a3CΔ (Novagen, N-terminal GST-His-S fusion modified to introduce 3C protease site). For expression of human β-actin in insect cells, pFastBac1-Hsβ-Actin-βThymosin (gift from Michael Way), was modified to remove the C-terminal β thymosin, and add an N-terminal His6 tag and incomplete TEV cleavage site (ENYLFQ’) and the R62D mutation to prevent polymerization ^35^ (pFastBac1-Hsβ-ActinR62D-His6-TEV).

### Protein purification

Proteins were expressed in E.coli Rosetta (DE3) with overnight induction at 18°C. For MRTF-A protein expression, cells were lysed in 50 mM Tris pH8, 500 mM NaCl, 1 % v/v Triton X-100, 0.1 mM PMSF, 10 mM Imidazole, sonicated and lysates cleared by centrifugation. For His6-MBP-MRTF fusions, lysate was loaded onto HisTrap HP column, washed with 25 mM Tris pH8, 500 mM NaCl, 10 mM Imidazole and eluted in 25 mM Tris pH8, 500 mM NaCl, 250 mM Imidazole. The eluted protein was gel filtered on HiLoad 26/600 Superdex 200 pg column in 20 mM Tris pH8, 250 mM NaCl, 0.5 mM TCEP. For purification of cleaved HA-MRTF, the lysate was bound on Ni-NTA agarose and washed with 25 mM Tris pH8, 500 mM NaCl, 10 mM Imidazole. S-TEV was added to the protein-bound beads and His6-MBP was cleaved overnight at 4°C. The cleaved protein was gel filtered as described above.

For SRF.DBD purification, cells were lysed in 50 mM Tris pH8, 300 mM NaCl, 0.5 mM EDTA, 0.1 mM PMSF, 0.5 mM TCEP, sonicated and lysate cleared by centrifugation. To remove DNA, the protein lysate was loaded onto Q Sepharose Fast Flow resin, and the flow through was collected and incubated with GST-resin. Protein-bound resin was washed with lysis buffer, followed by a wash with lysis buffer + 500 mM NaCl, and incubated with 3C-protease overnight at 4°C. Protein was recovered from the beads, concentrated and diluted with lysis buffer to reduce salt concentration to 250mM. Protein was applied to a ResourceS column and eluted in a salt gradient (250 mM – 1.5 M NaCl). Protein containing fractions were injected onto Superdex^TM^ 75 10/300 GL column in 25 mM Tris pH8, 100 mM NaCl, 0.1 mM EDTA, 0.5 mM TCEP and 0.1 mM PMSF.

Rabbit skeletal muscle α actin was prepared as described ^32^. Recombinant human β-actin was expressed from pFastBac vector using the Bac-to-Bac Baculovirus expression system (Thermo Fisher Scientific) through site-specific transposition in E. coli DH10Bac cells to create a Bacmid containing human β-actin R62D. Sf21 cells were transfected using FugeneHD and 2µg of Bacmid, followed by viral propagation through V0, V1 and V2. Protein expression was induced using V2 in Sf21 cells for 72h at 27°C. Cells were lysed in Hepes pH 7.5 20mM, NaCl 300mM, Imidazole 10mM, DTT 0.5mM, CaCl_2_ 0.25mM, ATP 0.5mM, Protease inhibitor tablet – 1/50ml of lysis buffer, 2 µl Benzonase and sonicated, with lysates cleared by ultracentrifugation at 41000 RPM. Lysates were filtered through a 0.40µm strainer, bound to Ni-NTA agarose, washed with 25 mM Tris pH8, 500 mM NaCl and 10 mM Imidazole and eluted from resin using wash buffer + 250 mM Imidazole. The eluted protein was gel filtered on HiLoad 16/60 Superdex 200 in 20 mM Tris pH8, 150 mM NaCl, 0.2 mM CaCl_2_, 0.2 mM ATP, 0.5 mM DTT, the protein collected and bound onto Ni-NTA agarose and incubated with S-TEV at 4°C overnight. Cleaved protein was recovered and concentration determined using ε_290_ 26,600 M^-1^cm^-1^ ^32^.

### BioLayer Interferometry

Assays were done in Octet buffer (20 mM Tris pH8, 150 mM NaCl, 0.1% Tween-20, 1 mg/ml BSA, 0.5 mM TCEP) and shaking at 1000 RPM. His6-MBP-MRTF fusion proteins in were immobilized on Ni-NTA sensor (VWR, 733-2142) at a concentration of 50 ng/µl (in 200 µl) to a wavelength shift of 2-2.5 nm, washed for 30 s in Octet buffer, and incubated for 100s with increasing concentrations of β-actin R62D or LB α-actin (LB-actin) (0, 0.312, 0.625, 1.25, 2.5, 5, 10, 20 µM). Actin was then washed off for 100s in Octet Buffer. Datapoints are the mean technical duplicates, with sensor stripping in 10mM Glycine and regeneration with 10mM NiCl_2_ between runs. Each experiment was repeated at least twice.

K_d_ was calculated by steady state analysis, based on a non-linear curve fit, plotting Response R at equilibrium versus [actin]. Binding curves were fitted using GraphPad Prism 11 using the one-site specific binding model with the following equation: 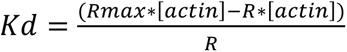. For proteins that were not saturated with Actin at the highest tested concentration R_max_ was constrained to the R_max_ of MRTF(155-404), 0.9965, making the assumption that all the MRTF-A constructs have the same maximal binding capacity. For these proteins, K_d_ is reported as a range calculated as best-fit value together with its 95% confidence interval for the curve fit using asymmetrical profile-likelihood method.

### Fluorescence Polarization anisotropy assay

Fluorescence Polarization assay was as described ^17^. Reactions (10 µl) in Tris pH8, 150 mM NaCl, 0.2 mM CaCl_2_, 0.2 mM ATP, 0.5 mM DTT contained 100 nM FITZ-RPEL2 peptide ^17^ and up to 20 µM LB-rabbit α-actin or human β-actin R62D.

### DNA pulldown assay

Since monomeric derivatives of MRTF-A, and myocardin itself, can bind SRF as a monomer ^6,9^, we used the monomeric N-terminal half of MRTF-A (residues 2-404, including the RPEL domain, SRF-interacting region and SAP domain. Assays contained recombinant SRF.DBD, N-terminally HA-tagged MRTF-A, and recombinant human β-actin R62D. Dynabeads^TM^ M-280 Streptavidin (Invitrogen, 11206D) were washed in Buffer A (20 mM Tris pH8, 2 M NaCl, 0.5 mM EGTA, 0.03 % NP-40) and 1µg (20pmol) biotinylated dsDNA oligonucleotides loaded in 0.5x Buffer A for 30min, followed by 3 washes in Buffer A, 1 wash in Buffer B (10mM Tris pH8, 1 mM EDTA, 0.02% NP-40), 1 wash in 1x Buffer C (20mM Tris pH8, 3 mM MgCl_2_, 200 mM NaCl, 0.5 mM EGTA, 0.04 % NP-40, 20 mM DTT). SRF.DBD was bound at 40 nM in 200 µl 1.5 mM Spermidine, 1 µg Poly[d(I-C)], 2x Buffer C, H_2_0 for 30 min. The beads were washed three times with Buffer C and incubated with 50 nM HA-MRTF-A and actin in 200µl 1.5 mM Spermidine, 1 µg Poly[d(I-C)], 2x Buffer C, 2-10 µM actin for 30 min. Following pulldown, the reaction supernatant immunoprecipitated using α-HA magnetic beads for 30 min. Both the DNA pulldown and the HA-IP beads were washed three times with Buffer C and analysed by SDS-PAGE and immunoblotting.

### Hydrogen-Deuterium Mass Spectrometry (HDX-MS)

MRTF-A derivatives were incubated with stoichiometric amounts of rabbit LB-actin (5:1 for Actin:MRTF(2-404), 1:1 for MRTF(155-404)) in 20 mM Tris pH8, 150 mM NaCl, 0.2 mM CaCl_2_, 0.2 mM ATP, 0.5 mM DTT. LB-actin titrations were performed as indicated in the legends. Samples were incubated in triplicate with 40 µl of D_2_O buffer either for 2s on ice or for 3s or 30s at room temperature. Reactions were quenched with chilled 2.4% v/v formic acid in 2M guanidinium hydrochloride, snap-frozen in liquid nitrogen and stored at -80°C. For analysis, protein was passed through an Enzymate pepsin column at 200 µl/min for 2 min and the peptic peptides were trapped and desalted on a 2.1 x 5 mm C18 trap column (Acquity BEH C18 Van-guard pre-column, 1.7 µm; Waters, 186003975). Trapped peptides were eluted over 11 min using a 5-43% gradient of acetonitrile in 0.1% v/v formic acid at 40 µl/min, and separated on a reverse phase column (Acquity UPLC BEH C18 column 1.7 µm, 100 mm x 1 mm; Waters, 186002346). Peptides were detected on a Cyclic mass spectrometer (Waters, UK) acquiring over a *m/z* of 300 to 2000, with the standard electrospray ionization (ESI) source and lock mass calibration using [Glu1]-fibrino peptide B (50 fmol/µl). The mass spectrometer was operated at a source temperature of 80°C with a spray voltage of 3.0 kV. Spectra were collected in positive ion mode.

All time points in an experiment were prepared together, and data acquired on the mass spectrometer on the same day. Peptide identification was performed by MS^e^ (Silva et al., 2005) using an identical gradient of increasing acetonitrile in 0.1% v/v formic acid over 12 min. The resulting MS^e^ data were analysed using Protein Lynx Global Server software (Waters, UK) with an MS tolerance of 5 ppm. Mass analysis of the peptide centroids was performed using DynamX software (Waters, UK). Only peptides with a score >6.4 were considered. First-round analysis and identification was done by the DynamX software; but all peptides (deuterated and non-deuterated) were manually verified at every time point for the correct charge state, presence of overlapping peptides, and correct retention time. Deuterium incorporation was not corrected for back-exchange and represents relative, rather than absolute change in deuterium levels. Changes in H/D amide exchange in any peptide may be due to a single amide or several amides within that peptide.

Uptake of Deuterium was determined as the average increase in molecular mass for all D-containing peptides derived from a particular pepsin peptide sequence. Relative Fractional Uptake (RFU) for a particular peptide represents the percentage uptake seen in the presence of LB-actin. Data were plotted in three ways. (1) Difference plots showing the difference in deuterium uptake in Daltons for individual peptides in the presence of LB-actin, ordered according to the MRTF-A sequence; (2) Peptide maps aligned with the MRTF-A sequence, shaded according to RFU (3) RFU at each residue, determined as mean RFU across all peptides containing that residue.

### AlphaFold structure prediction

β actin/MRTF-A structural ensembles were generated locally using AlphaFold3 (v3.0.1) ^31^ with 20 random seeds and 5 diffusion samples per seed (100 models per complex); MRTF-A/SRF/DNA structural ensembles were generated using 20 random seeds and 10 diffusion samples per seed (100 models per complex). For summary, see Table S3. β actin/MRTF-A complexes modelled were: wildtype mouse MRTF-A(140-404) (UniProt A0A5F8MQ33 residues 148-412, numbered 140-404 to match canonical mouse MRTF-A isoform numbering) and MRTF-A(140-404)GP-ER (G171E/P172R) each with 1 copy of human β-actin (residues 1-375, UniProt P60709) including 1 ATP and 1 Mg^2+^; and wildtype MRTF-A(2-404) or MRTF-A(2-404)GP-ER, each with 5 copies of human β-actin (1-375), including 1 ATP and 1 Mg^2+^ per actin chain. MRTF-A/SRF/DNA models used two copies of mouse MRTF-A(2-404), 2 copies of the human SRF minimal DNA-binding domain (residues 132-223), and a 70 bp double-stranded c-fos SRE region DNA duplex. Models were ranked by the standard AF3 ranking score and evaluated across all 100 predictions per complex for per-residue pLDDT, PAE, inter- and intra-chain heavy-atom contacts (≤4.0 Å), hydrogen-bonding geometry, and superposition onto previous LB-actin/MRTF-A (PDB 2V52 ^27^ and PDB 2YJF ^11^), SRF/DNA (PDB 1SRS, 1HBX ^10,11^), or MCM1/MATα2/DNA (PDB 1MNM ^12^)crystal structures as appropriate. Structure inspection and figure generation were performed using UCSF ChimeraX and PyMOL.

### CRISPR-Cas9 cell line generation

CRISPR-Cas9 was used to edit or inactivate *Mrtfa* and *Mrtfb* in NIH3T3 cells ^36^. Guide sequences were expressed using pSpCas9(BB)-2A-GFP (PX458). Guide sequences were expressed using pSpCas9(BB)-2A-GFP (PX458). For targeting 500,000 cells in 60 mm dishes were transfected with 4 µg guide plasmid DNA using Lipofectamine LTX, with 1 µl 10µM ssDNA HDR template as required. Cells were cultured for 48h, single-cell sorted by BFP (expressed from the sgRNA-Cas9 plasmid), and clones expanded.

To edit and/or inactivate *Mrtfa*, we targeted exon 7, which encodes RPEL3, using gRNA1 5’ GAGGCCTGGCCCCATGGAGC 3’ (Figure S7A). This guide also targets the closely related corresponding sequence in *Mrtfb* (5’ **A**AGGCCTGG**T**CCCATGGAGC 3’). For editing, gRNA1 was co-transfected with *Mrtfa* exon 7 HDR templates: these either introduce the GP-ER mutation (MRTF(A^GPER^) cells) or regenerate the wildtype RPEL3 sequence (MRTF(A^WT^) cells) together with a silent G->A change at codons L175V176 that inactivates the PAM motif to prevent re-editing.

To construct MRTF(A^GPER^) cells, we used HDR^GPER^ to target *Mrtfa* in wildtype NIH3T3 cells (guide underlined, edited bases in bold): GAAGAGAGCCAGGCTGGCTGATGACCTCAATGAAAAGATTGCACA<u>GAGGCCTG**AGAGG**ATGGAGC</u>T**A**GTGGAGAAGAATATCCTGCCTGTGGAGTCCAGCCTGAAGGAGGCTATCATTGGTGAGGAGGCTCCCACTCTGTATGGACCGTAGCCTG In MRTF A(GPER) cells, one *Mrtfa* allele contains the GP-ER mutation, and one allele is inactivated; in addition, both *Mrtfb* alleles are inactivated. RT-PCR confirmed that there is no exon skipping of the in frame *Mrtfa* exon 7.

To construct MRTF (AA) cells we first inactivated *Mrtfb* by targeting exon 10, which encodes the SRF-interaction region, using gRNA2 (5’ TTGCTACGGTGTTTGTCGTT 3’) (Figure S7B). This yielded MRTF(AA) cells, in which both copies of *Mrtfb* are inactivated. We then constructed MRTF(A^WT^) cells, by targeting *Mrtfa* in MRTF (AA) cells as above, using gRNA1 with HDR^WT^ (guide underlined, edited bases in bold): GAAGAGAGCCAGGCTGGCTGATGACCTCAATGAAAAGATTGCACA<u>GAGGCCTGGCCCCATGGAGC</u>T**A**GTGGAGAAGAATATCCTGCCTGTGGAGTCCAGCCTGAAGGAGGCTATCATTGGTGAGGAGGCTCCCACTCTGTATGGACCGTAGCCTG.

For gene inactivation or editing, cells were seeded at 500,000/well in 60 mm dishes and transfected with 4 µg DNA per well using Lipofectamine LTX. For MRTF-A RPEL3 edited cell lines, 1 µl of ssDNA HDR template and 4µg of plasmid DNA was used. Cells were cultured for 48h, then single-cell sorted by GFP expressed by the sgRNA plasmid) into 96-well plates, and expanded. Genomic DNA was isolated and region spanning the target amplified using PCR primers A1 and A2 (Figure S7A) and sequenced. Deletion or edited sequences at the cut sites, and PAM motif editing, were confirmed using Synthego ICE (https://ice.editco.bio/). Since the target RPEL3 exon is small, large deletions were identified using primer pairs A6+A7 (exons 6 and 8). Testing for skipping of the in-frame exon 7 was by RT-PCR with primer pairs A5+A8 or A6+A8 (Figure S7A). Primers, guides and HDR templates are listed Table S6.

### Antibodies and immunofluorescence

Antibodies used were HA (16B12, BioLegend, MMS-101R), FLAG (M2, Sigma, F3165), MRTF-A residues 447-784 (Covalab, made to order), MRTF-A (sc-21558, Santa Cruz), SRF (16821-1-AP, Proteintech), pan-Actin (Cell Signalling, 4968S). For immunofluorescence, cells were fixed with 4 % PFA for 10 min and permeabilised with 0.2 % Triton in PBS for 20 min. Blocking and antibody incubation was done in 10% FCS with 0.5% Fish Skin Gelatin in PBS.

### qRT-PCR analysis

Cells were grown in 6-well plates and maintained in 0.3% FCS for 24h before treatment. RNA was extracted using the GenElute Mammalian total RNA Kit (Sigma) in 50 µl water. RNA was treated with DNA’se I for 15 min at 37°C and incubated with 1 µl of EDTA for 10 min at 65°C. First Strand Synthesis system was used to synthesise cDNA according to manufacturers instruction (Invitrogen). RT-qPCR analysis was done using SYBR-Green (for primers, see Table S6) using the ABI Prism 7900HT Sequence detection system. The quantity of material in the sample was assessed using a standard curve and all results were normalized to GAPDH expression.

### Chromatin Immunoprecipitation

Cells were fixed with 1 % formaldehyde for 10 min at 37°C, quenched in 250 mM Glycine, washed with PBS and collected in PBS (supplemented with protease inhibitors - PIC). Pellets were washed in Buffer A (5 mM Hepes pH8, 85 mM KCl, 0.5 % Triton-X-100, PIC, 1mM PMSF), Buffer A without Triton-X-100, and nuclei resuspended in Buffer B (50 mM Hepes pH8, 1 % SDS, 10 mM EDTA, PIC, 1 mM PMSF). Samples were sonicated in Bioruptor (4 cycles low intensity, 15s on/45s off), diluted 2 X with Buffer C (50 mM Hepes pH7.5, 150 mM NaCl, 1 % Triton-X-100, 0.1 % Na-deoxycholate, PIC, 1 mM PMSF), and 1/10 sample was used for Input. For the IP, sample was incubated with antibody coupled Protein G Dynabeads at 4°C overnight, washed with Buffer C, Buffer D (10 mM Tris pH8, 0.25 M LiCl, 1 mM EDTA, 0.5 % NP-40, 0.5 % Na-deoxycholate), TE pH8, and eluted in 25 mM Tris pH7.5, 5 mM EDTA and 0.5 % SDS for 25 min at 65°C. Both Input and IP were reverse crosslinked with Proteinase K at 65 °C, and the DNA was purified and used for RT-PCR and ChIP sequencing.

### ChIP-seq analysis

MRTF-A ChIP-seq libraries from NIH3T3 cell lines (MRTF(AA/BB) and cell lines MRTF(AA), (*Mrtfb*^-/-^); MRTF(A^WT^), (*Mrtfa*^+/-^*Mrtfb*^-/-^); and MRTF(A^GPER^), (*Mrtfa*^GPER/-^*Mrtfb^-^*^/-^) were prepared using the NEB Ultra II DNA Kit for Illumina. Samples were sequenced using paired-end strategy on the Illumina NovaSeqX platform. Raw sequencing reads were processed using the publicly available nf-core chipseq pipeline v2.0.0 ^37^ (https://nf-co.re/chipseq/2.0.0/) with the BWA ^38^ aligner option against the mouse genome assembly GRCm38 and Ensembl GRCm38 release 102 annotations. The Encode GRCm38 blacklist regions v1.0 was applied to filter out problematic regions.

The analysis used the set of inducible SRF sites defined previously ^28^. The original set of 2133 peaks was lifted over from GRCm37 to GRCm38. Peaks were then re-centered around summit positions and extended to ±250 bp to yield fixed-width 500-bp intervals using Diffbind v3.20.0 ^39^. Only peaks with a read count signal of at least 10 in at least one sample were kept. This yielded a set of 1787 refined peaks for analysis (Table S2). Peaks were annotated using the “annotatePeakInBatch” function from the ChIPpeakAnno v3.38.1 package ^40^ against the protein-coding gene annotations from Ensembl GRCm38 release 102. Gene assignments were made on the basis of peak-center minimal proximity to a gene’s transcription start site (TSS).

Consensus peak analysis using affinity (read count) data was conducted using DiffBind v3.20.0. Reads were counted from the nf-core chipseq pipeline alignment files (BAM) over the consensus peak set definitions, and input control read counts were subtracted from the corresponding ChIP sample reads at each interval. Normalisation was performed using DiffBind’s background approach.

To identify condition-dependent changes in the unedited (MRTF(AA/BB)) NIH3T3 cells, differential binding was tested in DESeq2 v1.44.0 ^41^ with a likelihood ratio test (LRT) (full model ∼ replicate + condition; reduced model ∼ replicate). Peaks with an adjusted p-value below 0.05 were considered differentially bound (508 peaks; Table S2).

To explore significant differences across the series of time points and treatments in any genotype, including genotype-dependent responses, a second DESeq2 LRT was performed (full model ∼ replicate + condition + genotype + condition:genotype; reduced model ∼ replicate + genotype). Peaks with an adjusted p-value below 0.05 were considered differentially bound, yielding 899 peaks (Table S2). To characterise the dynamics of differentially bound regions across conditions and genotypes, normalised read counts at significant peaks were mean-centered per peak and visualized as heatmaps using the ComplexHeatmap v2.20.0 package. K-means clustering was applied (k=4) to split the data into slices of similarly behaving peaks. Within each slice, peaks were clustered using a Euclidean distance and Ward.D2 linkage.

### Data Availability

AF3 prediction data (Table S3) are deposited on Model Archive. DOI: (not active) 10.5452/ma-t3ryz; DOI: (not active) 10.5452/ma-wdpyl; DOI: (not active) 10.5452/ma-gpoio; DOI: (not active) 10.5452/ma-392us; DOI: (not active) 10.5452/ma-c7z5d ChIP-seq data have been deposited at NCBI Gene Expression Omnibus (GEO) under accession number GSE355181. For SRF site coordinates, see Table S2. The HDX-MS data will be deposited to the ProteomeXchange Consortium via the PRIDE repository. For data summaries, see Tables S4, S5).

## SUPPLEMENTARY FIGURE LEGENDS

**Figure S1.**
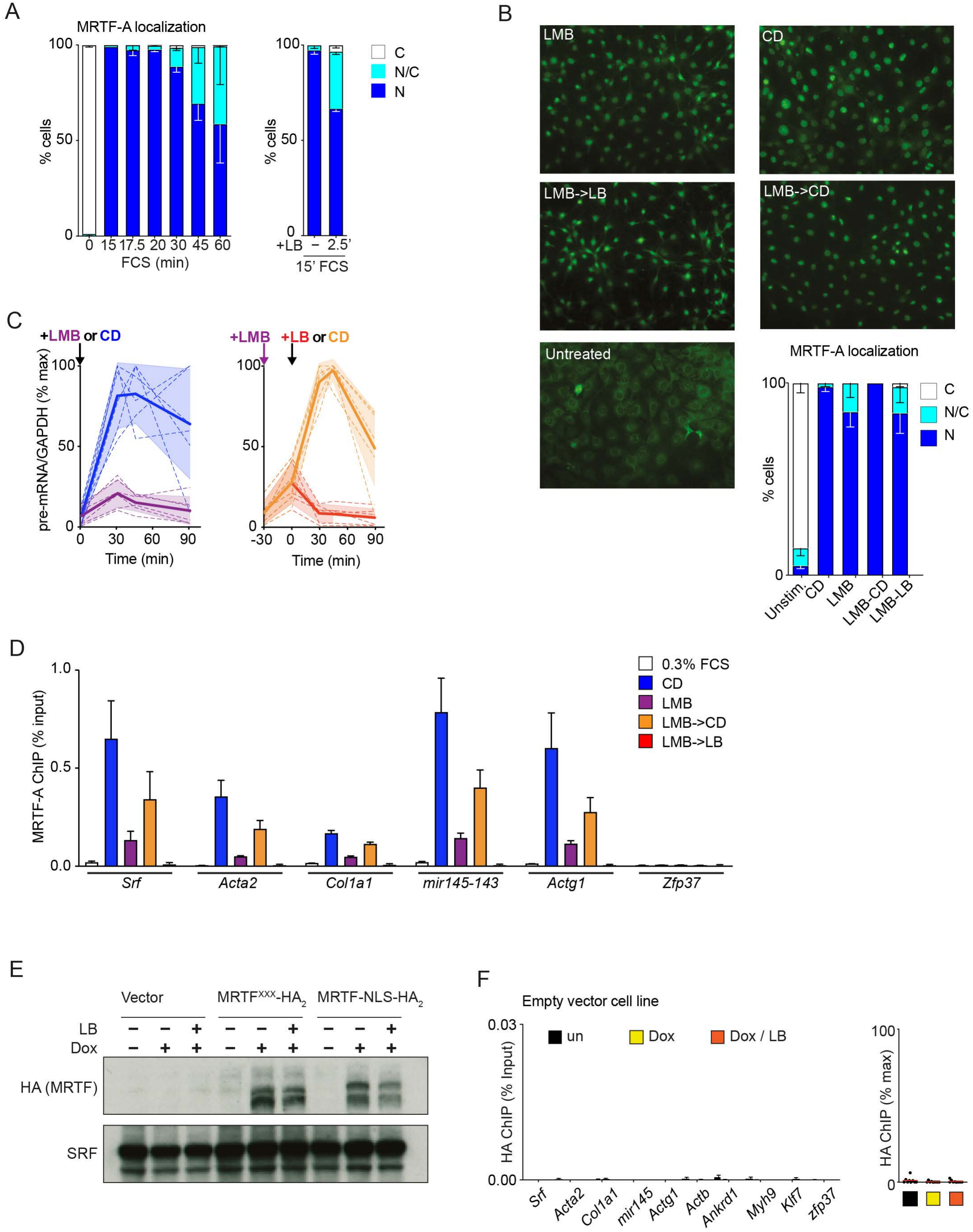
G-actin inhibits MRTF recruitment to SRF on DNA. A. MRTF subcellular localization in the experiment shown in Figure 1A. NIH3T3 cells were serum-stimulated with or without addition of LB. MRTF-A subcellular localisation was assessed by immunofluorescence, and scored as predominantly nuclear (N), pancellular (N/C) or predominantly cytoplasmic (C). (150-300 cells / condition). B. Cells were treated with cytochalasin D (CD) or leptomycin B (LMB) for 30 min, or with LMB for 30min followed by CD or LB for 30 min; MRTF-A subcellular localisation was assessed by immunofluorescence, and scored as in (A). C. Disruption of G-actin/MRTF-A interaction is required for transcriptional activation by nuclear MRTF-A. Left, cells were treated for 30, 45 or 90 minutes with CD or LMB; right, cells were treated with LMB for 30 minutes followed by CD or LB for 30, 45 or 90 minutes (right panel). Transcription of MRTF-SRF target genes *Acta2, Ctgf, Cyr61, Dstn, Sorbs2* and *Srf* was analysed by intronic qRT-PCR. Data are biological triplicates; thick line, mean signal normalised to maximum as 100%, shading, SD; dotted lines, individual genes. See Table S1. D. Disruption of G-actin/MRTF-A interaction is required for efficient recruitment of MRTF-A to SRF target genes. NIH3T3 cells were treated as in (B) and MRTF-A recruitment to SRF binding sites analysed by ChIP at the indicated SRF targets, and control *Zfp37*. E. Immunoblot analysis of HA-MRTF derivative expression in the experiment shown in Figure 1C. F. HA-MRTF-A ChIP on control HA-empty vector cell line, analysed in parallel with the experiment shown in Figure 1C.

**Figure S2.**
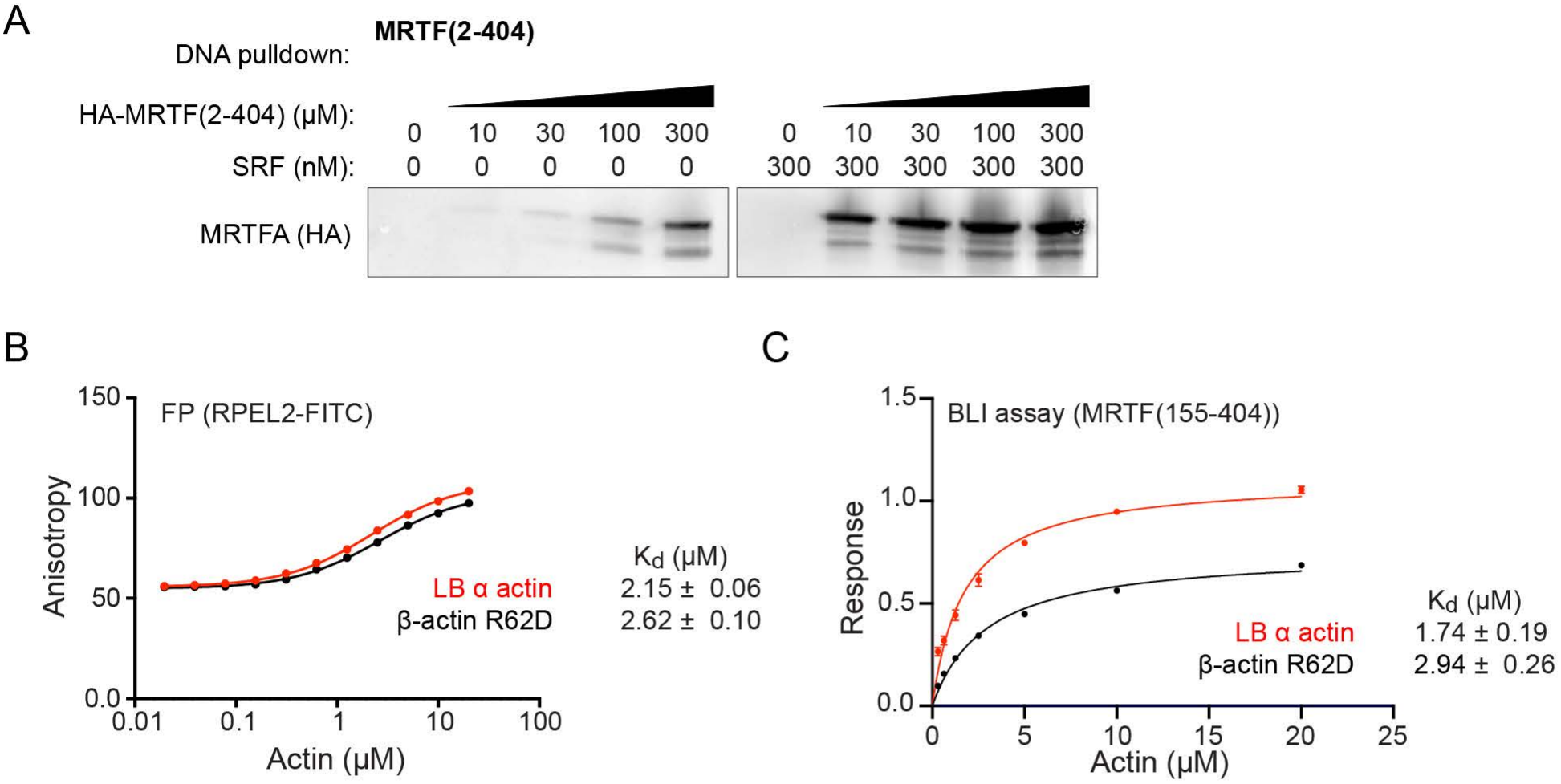
DNA pulldown assays and G-actin comparisons. A. DNA pulldown assays performed with increasing amounts of MRTF(2-404) with or without SRF.DBD present at 60 pmole/reaction. B. Fluorescence polarization anisotropy analysis of binding of LB-bound rabbit skeletal muscle α-actin (LB-actin) or recombinant human β-actin R62D to FITC-RPEL2 peptide from MRTF-A. Data are mean of four technical replicates. C. BioLayer Interferometry analysis of binding of LB-bound rabbit skeletal muscle α-actin (LB-actin) or human β-actin R62D to HIS_6_-MBP MRTF(155-404). Data are from a single experiment, two technical replicates per point.

**Figure S3.**
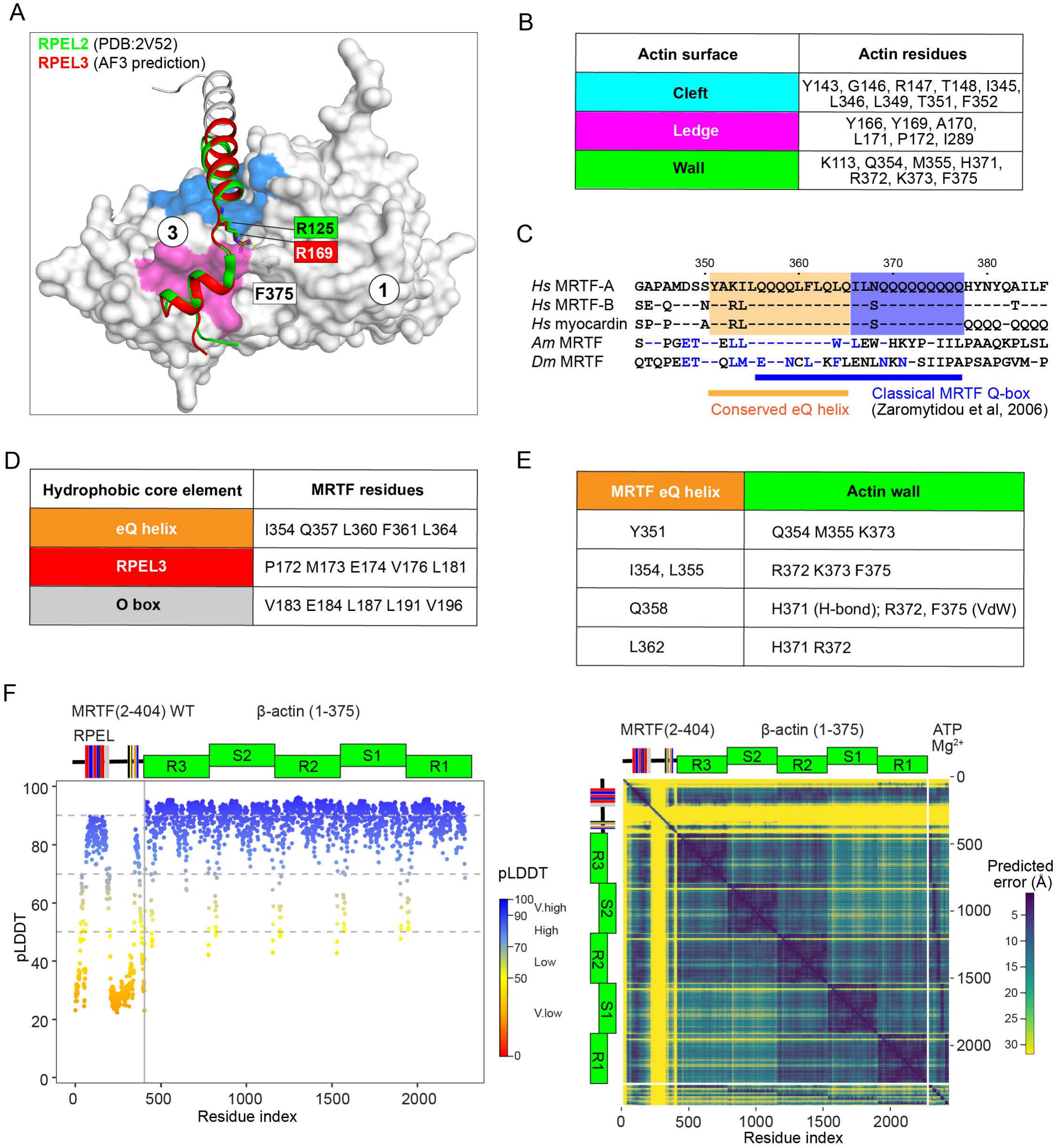
AF3 prediction of G-actin / MRTF-A interactions. A. Overlay of the AF3-predicted MRTF(155-404) RPEL3/actin interaction and the crystal structure of RPEL2/LB-actin (PDB 2V52)^32^. The RPEL motif is highlighted in red (AF3 prediction) or green (PDB 2V52), with the interaction between R125 (RPEL2) and R169 (RPEL3) and actin F375 highlighted in stick representation. The actin subdomain 1/3 hydrophobic cleft and and ledge surfaces are highlighted in blue and magenta respectively. The C-terminal carboxylate salt bridge between R169^RPEL3^ and F375^actin^ is predicted in 95/100 AF3 models (median 2.94 Å; bidentate in 69 models)(see Table S3). B. Actin residues comprising the hydrophobic cleft, ledge and wall surfaces. C. Conservation of the Q-box sequences between vertebrates and invertebrates ^9^. Dashes indicate identity with human MRTF-A. The conserved eQ helix is highlighted in orange, remained on the classical Q box sequence in blue. Sequences are: *Homo sapiens* MRTF-A (UniProt: Q969V6), MRTF-B (UniProt: Q9ULH7) and Myocardin (UniProt: Q8IZQ8); *Drosophila melanogaster* MRTF (UniProt: Q6B4I4), and *Apis mellifera* MRTF. Examination of multiple insect MRTF sequences reveals that *Drosophila* and *Apis* represent two major classes of sequence. D. Predicted hydrophobic core residues contributed by the eQ, O box and RPEL3 α2 helices. E. Predicted contacts between the eQ helix and the actin wall. Contacts are hydrophobic, apart from Q358^eQ^, which hydrogen bonds via Nε2 with the H371^actin^ main-chain carbonyl (2.8 Å) and makes Van der Waals contacts with the H371^actin^ and R372^actin^ side chains. F. AlphaFold3 prediction of interaction between MRTF-A(2-404) and 5 copies of human Mg^2+^ATP β-actin. Of 100 models, 90 (18 of 20 seeds; ipTM up to 0.82) assembled a pentavalent G-actin/MRTF-A complex that matched the crystal structure (PDB 2YJF)^20^, with the eQ helix always docking onto the RPEL3 actin. Of these 90 pentavalent models, all showed the Q357^eQ^ N-cap, and 88 showed the R169^RPEL3^-F375^actin^ salt bridge (median 2.99 Å) (Table S3). pLDDT and PAE plots are presented as in Figure 3. MRTF-A sequences are shown schematically: RPEL motifs, red; O box, grey; B1 box, black (heptapeptide sequence in yellow); eQ helix, orange; remaining Q-box sequences in blue.

**Figure S4.**
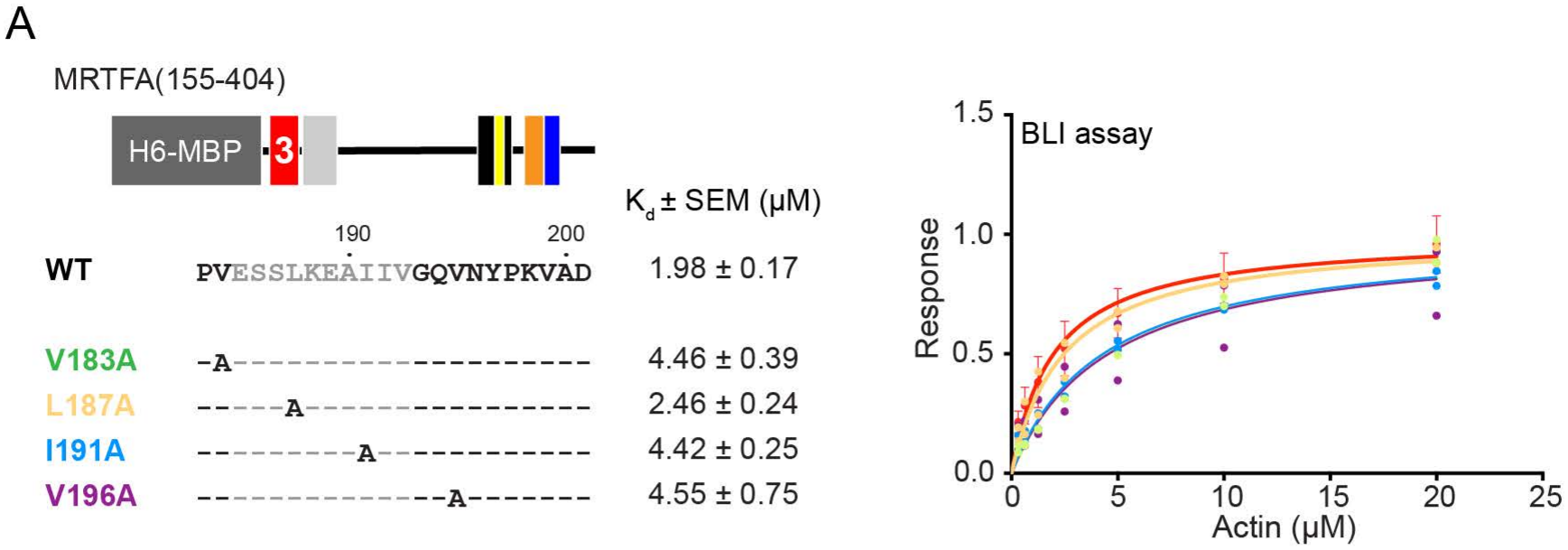
Validation of the AF3 prediction by biolayer interferometry. A. Biolayer Interferometry analysis of G-actin binding to His_6_-MBP MRTF(155-404) O-box point mutants. MRTF-A sequences are shown schematically: RPEL3, red; O box, grey; B1 box, black (heptapeptide sequence in yellow); eQ helix, orange; remaining Q-box sequences in blue. Assays were done with Latrunculin B rabbit α-actin (LB-actin). Left, sequences and K_d_ values; right, binding curves. Data are wildtype: mean ± SEM, n=6; all mutants, mean ± half-range, n=2.

**Figure S5-1.**
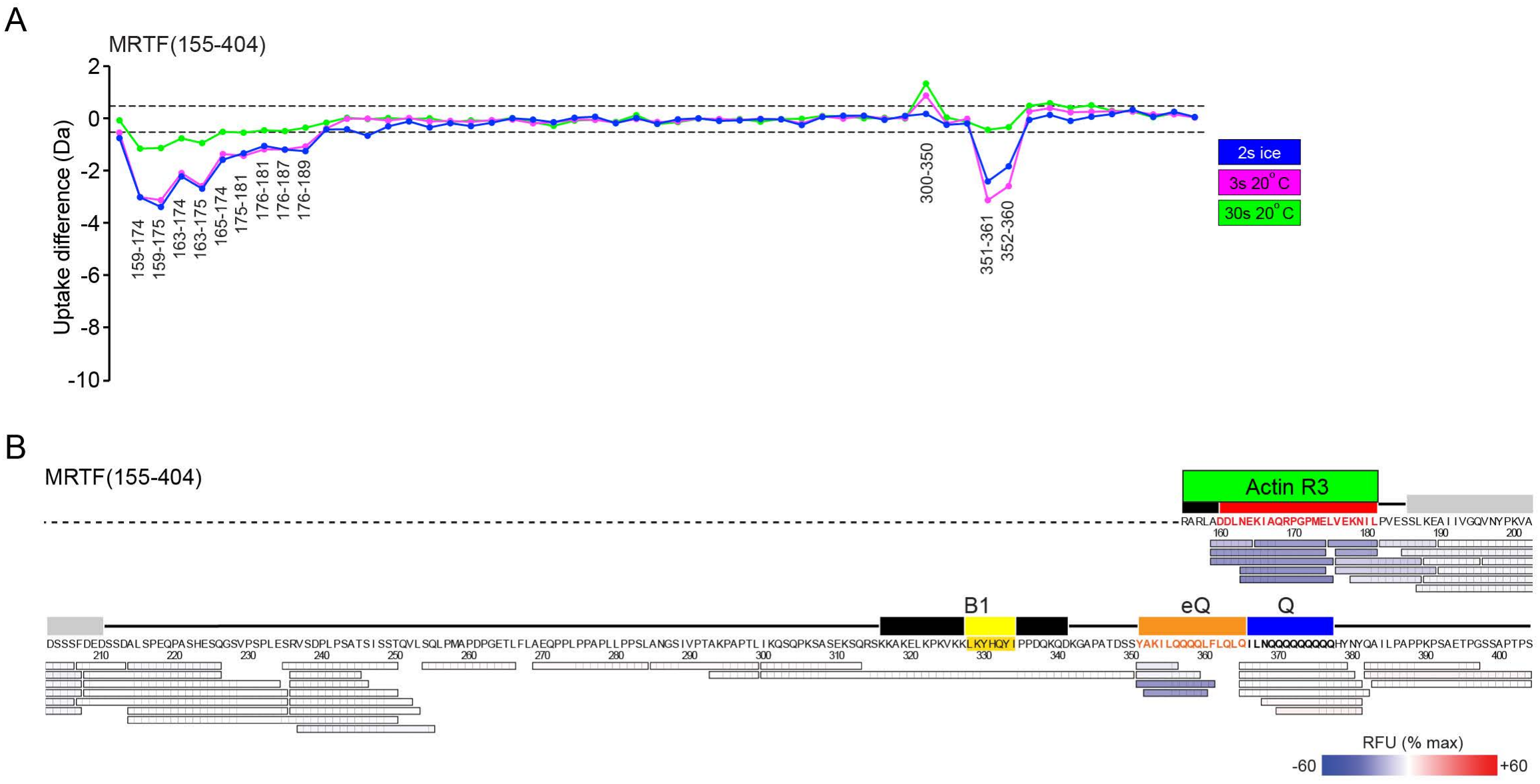
HDX-MS analysis of G-actin/MRTF(155-404) interaction. A. Difference plot comparing MRTF(155-404) deuterium uptake in the presence or absence of LB-actin at equimolar ratio. Deuterium exchange was allowed to occur for various times, and MRTF-A analysed by HDX-MS following digestion with pepsin. Data are the difference in weighted mean Deuterium uptake for each MRTF-A peptide, ordered by N- and then C-terminal residue. Exchange times were 2s on ice (blue), 3s at 20°C (magenta) or 30s at 20°C (green). B. Deuterium exchange was carried out on MRTF(155-404) for 2s on ice in the presence or absence of LB-actin at equimolar ratio. Following pepsin digestion, peptides were analysed by HDX-MS. MRTF(155-404) pepsin peptides are shown, shaded according to their relative fractional deuterium uptake (RFU) in the presence of LB-actin (blue – protection, red – exposure). Peptides detected 53; sequence coverage, 96.4%, average redundancy, 3.49; see also Table S4. MRTF-A is shown schematically above the sequence with RPEL motifs in red, O box in grey, B1 box in black (heptapeptide sequence in yellow), eQ helix in orange, remaining Q-box sequences in blue, and actin-contacted sequences 2YJF, ^20^ in green.

**Figure S5-2.**
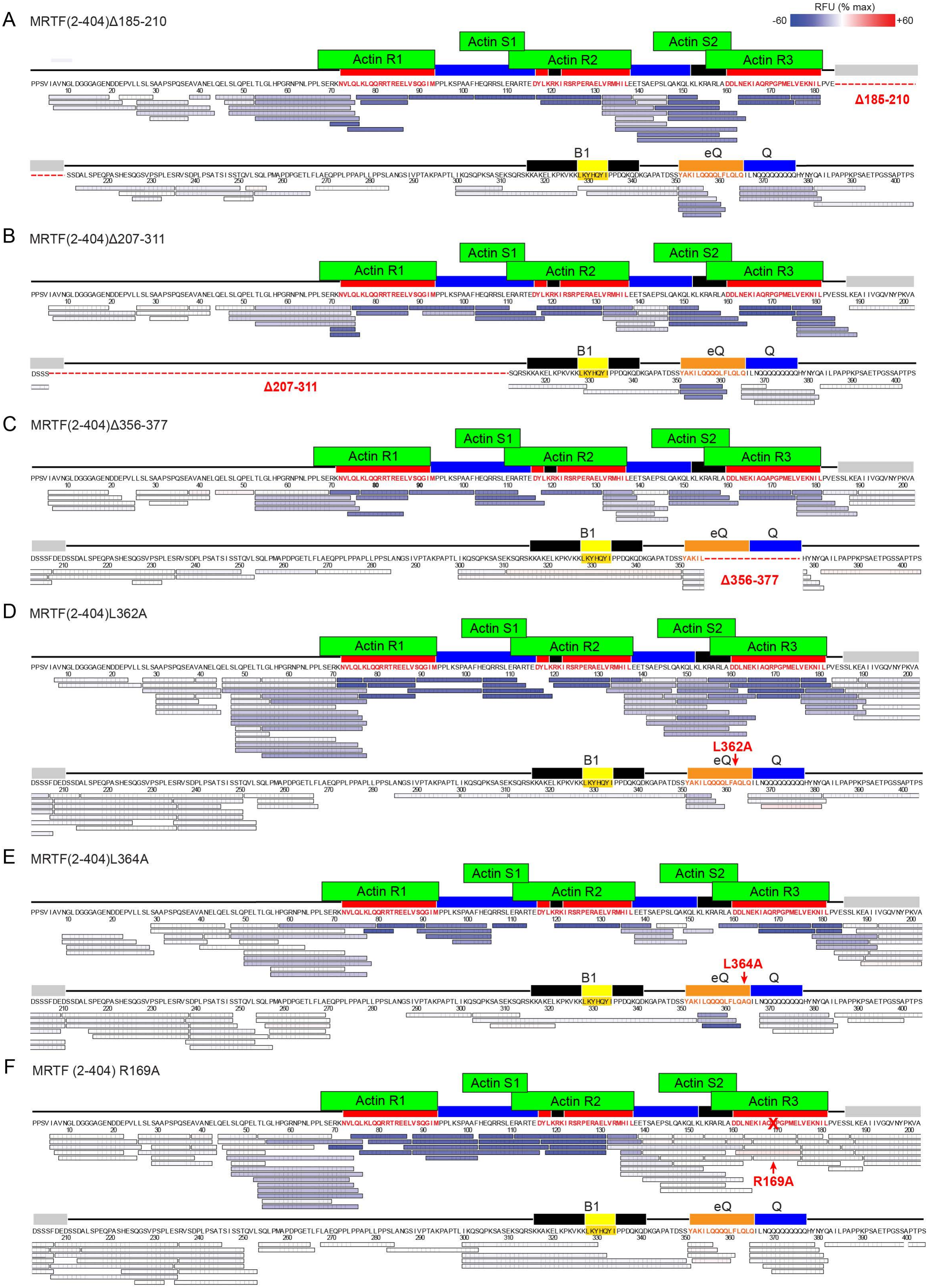
Peptide coverage and relative fractional deuterium uptake plots for MRTF(2-404) derivatives. Deuterium exchange was carried out on MRTF(2-404) for 2s on ice in the presence or absence of LB-actin at 5:1 actin:MRTF-A molar ratio. Following pepsin digestion, peptides were analysed by HDX-MS. MRTF(2-404) pepsin peptides are shown, shaded according to their relative fractional deuterium uptake (RFU) in the presence of actin (blue – protection, red – exposure); see also Table S4. MRTF-A is shown schematically above the sequence with RPEL motifs in red, O box in grey, B1 box in black (heptapeptide sequence in yellow), eQ helix in orange, remaining Q-box sequences in blue, and actin-contacted sequences 2YJF, ^20^ in green. A. MRTF(2-404)Δ185-210. Peptides detected, 69; sequence coverage, 92.6%, redundancy, 2.74. B. MRTF(2-404)Δ207-311. Peptides detected, 52; sequence coverage, 96.3%, redundancy, 2.45. C. MRTF(2-404)Δ356-377. Peptides detected, 58; sequence coverage, 94.8%, redundancy, 2.37. D. MRTF(2-404)L362A. Peptides detected, 112; sequence coverage, 94.5%, redundancy, 4.74. E. MRTF(2-404)L364A. Peptides detected, 84; sequence coverage, 93.1%, redundancy, 3.56. F. MRTF(2-404)R169A. Peptides detected, 119; sequence coverage, 94.8%, redundancy, 4.89.

**Figure S6-1.**
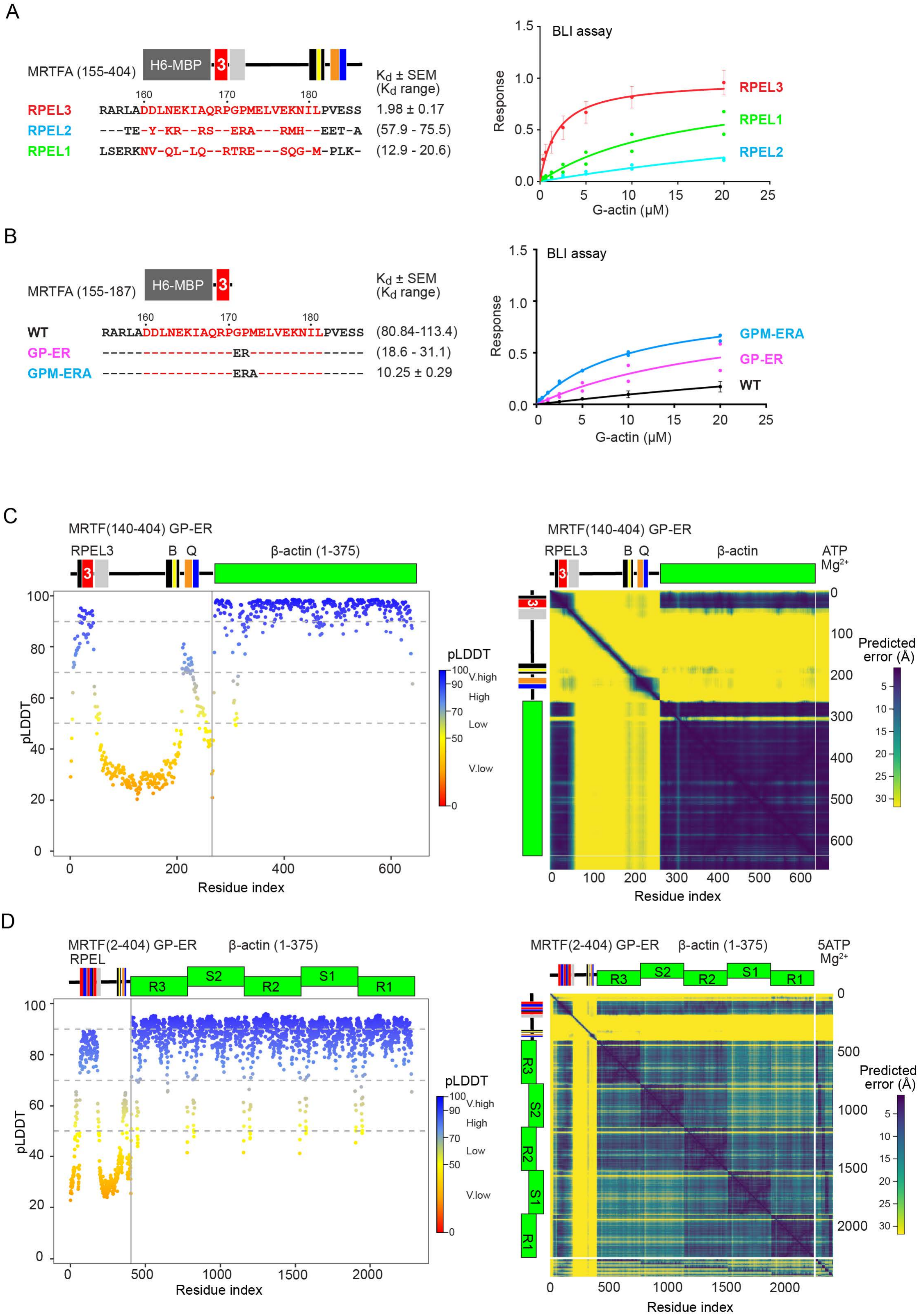
RPEL3 mutants and eQ helix recruitment. A. Biolayer Interferometry analysis of LB-actin binding to RPEL1 and RPEL2 substitution derivatives of MRTF(155-404), expressed as HIS_6_-MBP fusion proteins. Assays were done with LB-actin. MRTF-A sequences are shown schematically, with RPEL motifs in red, O box in grey, B1 box in black (heptapeptide sequence in yellow), eQ helix in orange, remaining Q-box sequences in blue. Response curves are at right. Data are mean ± SEM or estimated range. MRTF(155-404) WT, n=6; RPEL2, n=2; RPEL1, n=2. B. Biolayer Interferometry analysis of LB-actin binding to RPEL3 point mutant derivatives of MRTF(155-187), performed as in (A). Data are mean ± half-range, or estimated range. MRTF(155-187) WT, n=3; GP-ER, n=2; GPM-ERA, n=2. C. AF3 prediction of MRTF(155-404)GP-ER with human Mg^2+^ATP β-actin. Of 100 models examined, all dock actin with RPEL3, but docking of the eQ helix onto the RPEL3-bound actin is abolished in all 100 models examined (Table S3). Left, pLDDT values for the O-box and eQ helix are markedly reduced; right, PAE plot indicates no fixed relative orientation between the eQ helix region and actin. Compare with Figure 3A, 3B. D. AF3 prediction of wildtype MRTF(2-404)GP-ER with 5 molecules of human Mg^2+^ATP β-actin. 90/100 models assembled the pentavalent actin/MRTF-A complex (PDB 2YJF), but in all of these the eQ helix does not dock with the RPEL3-bound actin (Table S3). Left, pLDDT values for the O-box and eQ helix are markedly reduced; right, PAE plot indicates no fixed relative orientation between the eQ helix region and actin. Compare with Figure S3F.

**Figure S6-2.**
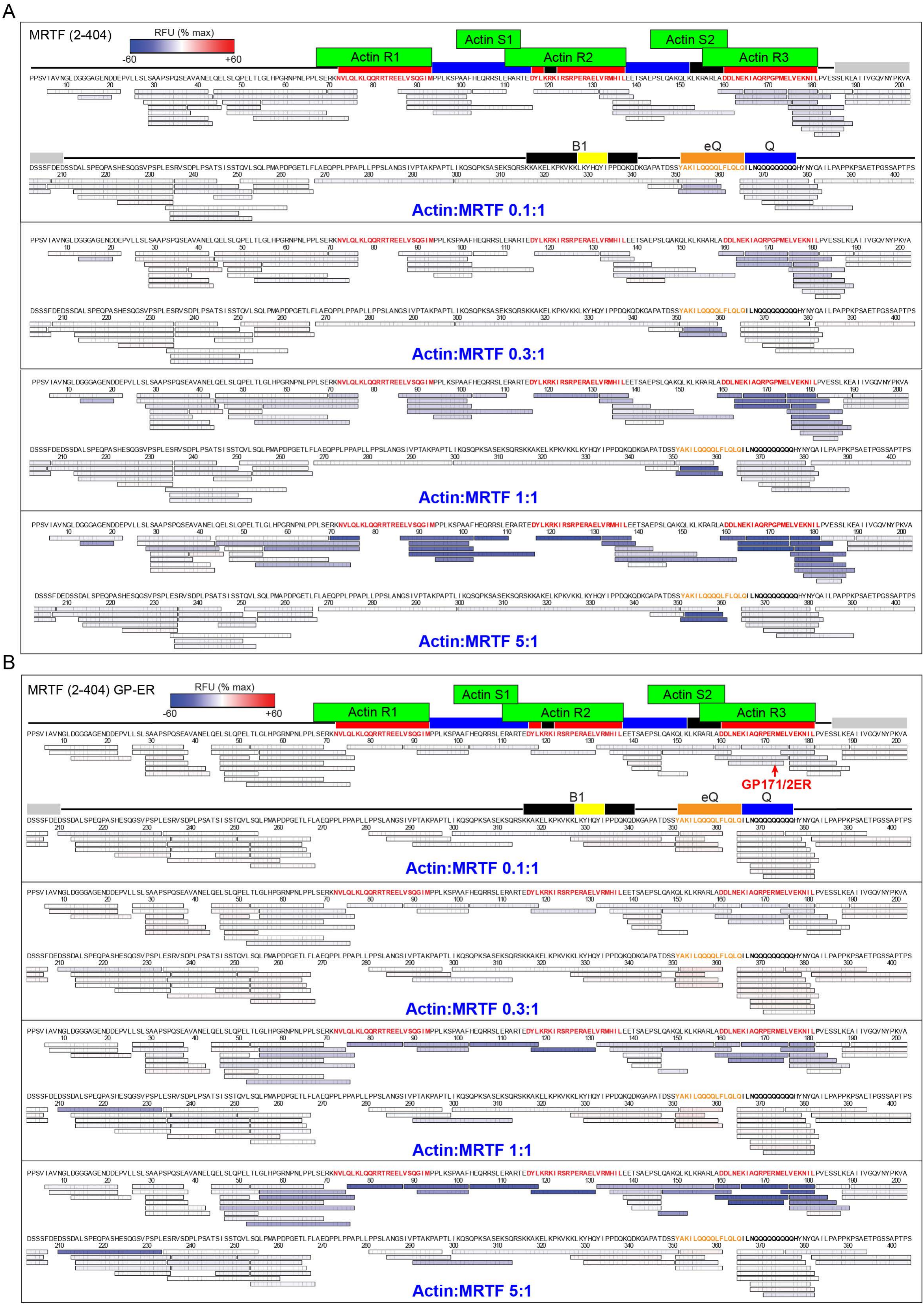
The RPEL3 GP-ER mutation alters actin loading dynamics. Deuterium exchange was carried out for 2s on ice in the presence of increasing amounts of LB-actin as indicated. Following pepsin digestion, peptides were analysed by HDX-MS. MRTF(2-404) pepsin peptides are shown, shaded according to their relative fractional deuterium uptake in the presence of actin (blue – protection, red – exposure); see also Table S5. MRTF-A is shown schematically above each sequence with RPEL motifs in red, O box in grey, B1 box in black (heptapeptide sequence in yellow), eQ helix in orange, remaining Q-box sequences in blue, and actin-contacted sequences PDB 2YJF, ^20^ in green. Yellow shading, no sequence coverage. A. G-actin loads first on RPEL3-eQ in wildtype MRTF(2-404). Peptides detected 85; sequence coverage, 95.8%, average redundancy, 3.43. B. G-actin loads uniformly on MRTF(2-404)GP-ER. Peptides detected 78; sequence coverage, 96.3%, average redundancy, 3.09.

**Figure S7.**
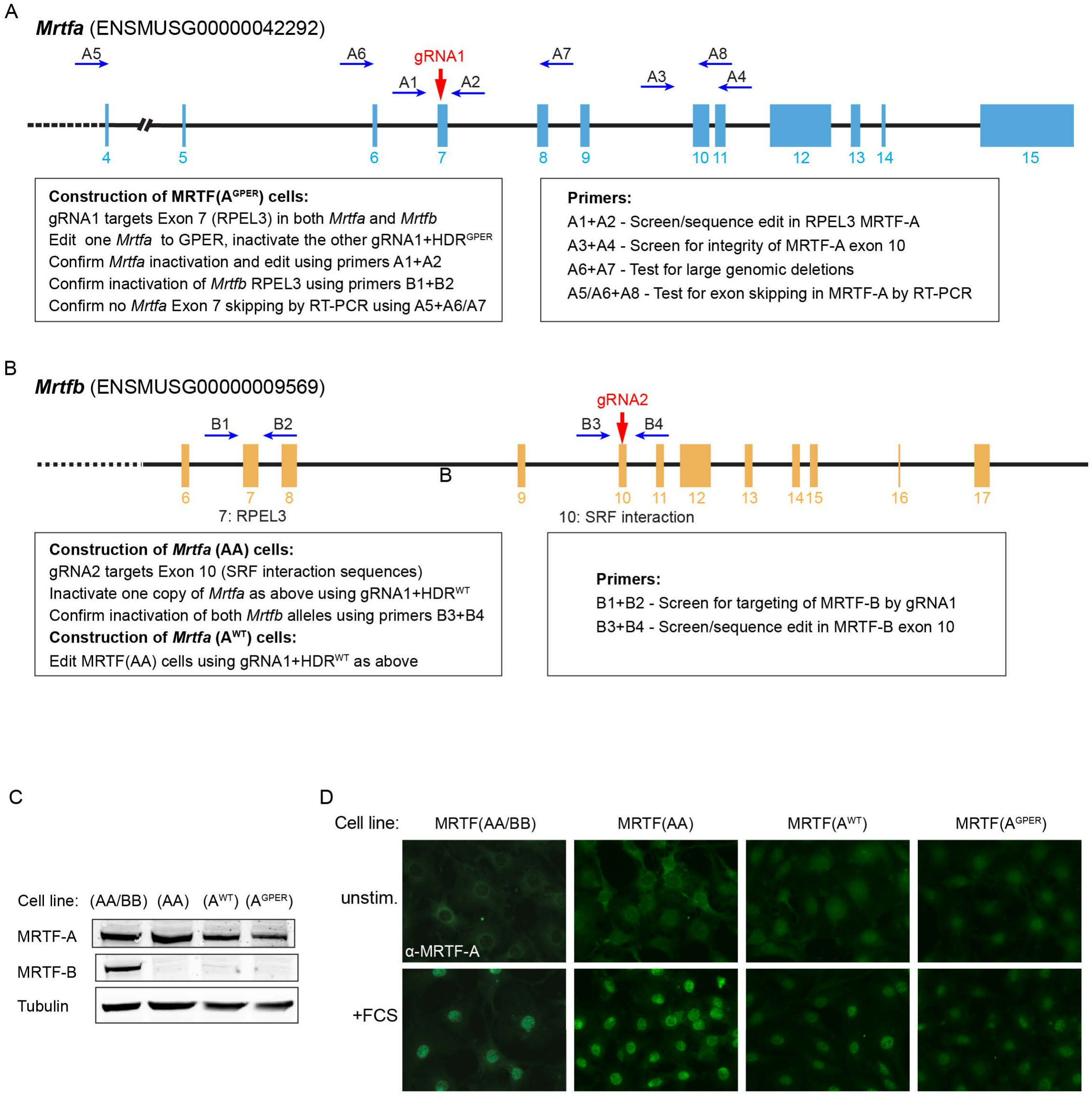
MRTF-A regulation by G-actin is dependent on eQ helix recruitment. A. *Mrtfa* (ENSMUSG00000042292) gene structure, targeting guides and analysis primers. Primers are not to scale; arrow tips denote position of the sequence. Cell line construction and uses of primer pairs are summarised below. Note that gRNA1 targets both *Mrtfa* and *Mrtfb* exon 7 sequence due to high sequence conservation and therefore also targets and inactivates the *mrtfb* gene with high efficiency. B. *Mrtfb* (ENSMUSG00000009569) gene structures and targeting guides, presented as in (A). C. Immunoblot analysis of NIH3T3 cell lines MRTF(AA/BB) (unedited), MRTF(AA), MRTF(A^WT^), and MRTF(A^GPER^). Tubulin is loading control. D. Immunofluorescence analysis of MRTF-A in NIH3T3 cell lines MRTF(AA/BB) (unedited), MRTF(AA), MRTF(A^WT^), and MRTF(A^GPER^), maintained in 0.3% FCS for 24h with or without subsequent stimulation with 15% FCS for 30 min.

**Figure S8.**
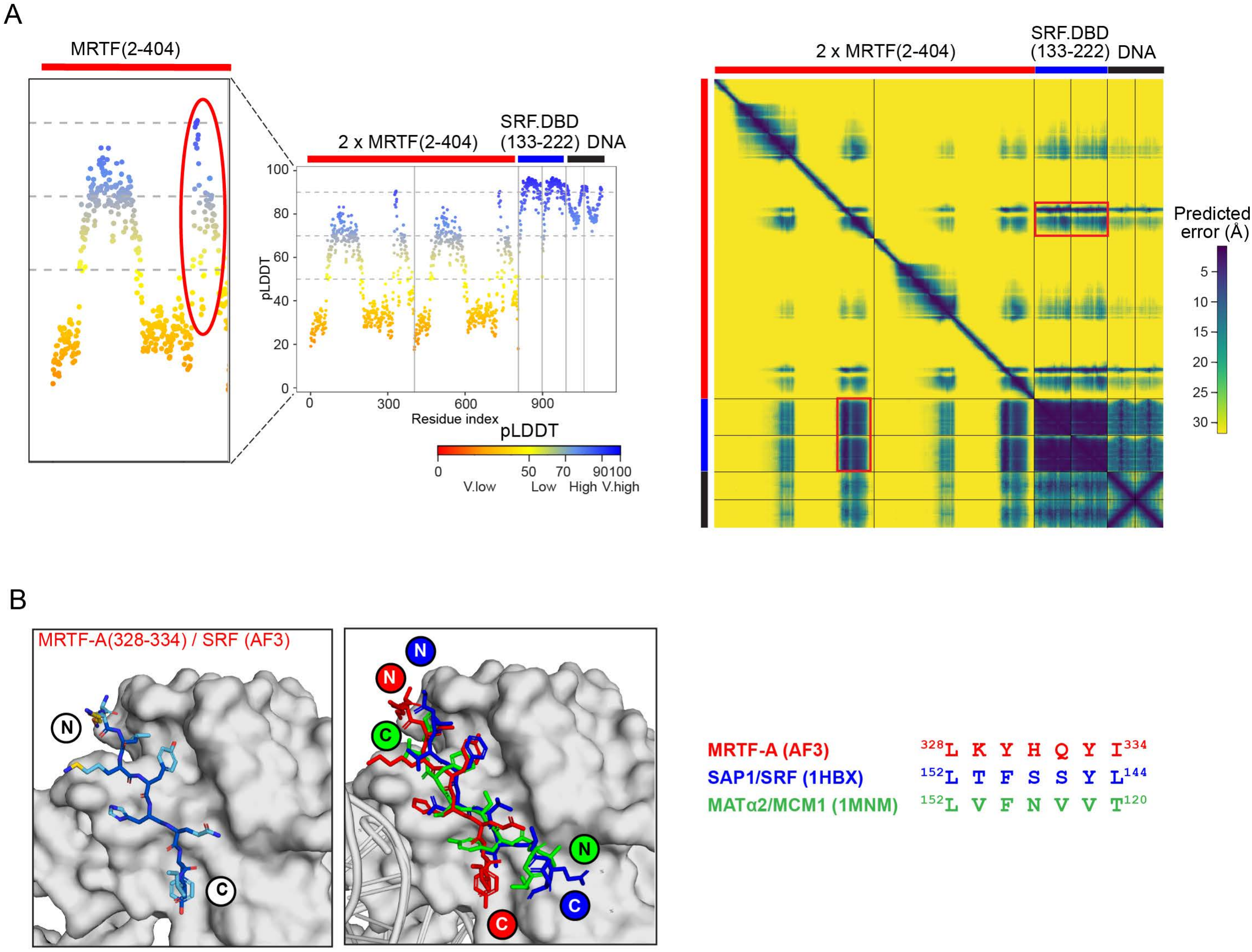
Regulation of MRTF-SRF interaction by actin. A. AF3 prediction of interaction between MRTF-A, SRF, and DNA. Modelling included 2 copies of MRTF(2-404), the SRF DNA-binding domain (dimer of residues 132-222), and 70bp c-fos SRE region DNA (Table S3). Figure shows pLDDT (left) and PAE (right), plotted as in Figure 3; on the enlargement, one of the heptapeptide-eQ sequence copies is highlighted by an ellipse. The prediction aligns with the SRF.DBD / DNA crystal structure PDB 1SRS, ^11^ with α-carbon RMSD 0.328 Å. B. Left, AF3-predicted interaction between MRTF-A heptapeptide (residues 328-334; sticks, coloured according to pLDDT) and SRF (surface representation, grey). Right: comparison of predicted MRTF-A heptapeptide/SRF interaction (red) with similar β-strand additions in the TCF B-box/SRF (PDB 1HBX; green), and yeast MATα2/MCM1 (PDB 1MNM; blue) complexes. MATα2 trajectory is superimposed on the SRF surface by superimposing the SRF and MCM DNA binding domains. Right, schematic showing different direction of β strands in the different complexes.

## SUPPLEMENTARY TABLE LEGENDS

**Supplementary Table S1. Gene expression.**

Data supporting Figure 1A, sensitivity of serum induced SRF target gene expression to latrunculin B, summarised by individual genes. Data supporting Figure S1C, SRF-targets gene are not induced in LMB-treated cells unless Actin/MRTF interaction is disrupted; and this correlates with MRTF recruitment to SRF binding sites.

**Supplementary Table S2. ChIP-seq**

SRF binding sites from ref. 28 are listed, along with (i) the 508 sites identified by LRT analysis as showing significant change upon serum stimulation/LB treatment of either unedited NIH3T3 cells (MRTF(AA/BB) cells) (Figure 1B), and (ii) the 899 sites identified by LRT analysis as showing significant change upon serum stimulation/LB treatment of MRTF(AA/BB), MRTF(AA) MRTF(A^WT^) and MRTF(A^GPER^) cells.

**Supplementary Table S3. AF3 summary**

Summary of AF3 predictions for G-actin/MRTF-A and MRTF-A/SRF/DNA interactions.

**Supplementary Table S4. HDX-MS – Fig 5**

MRTF-A constructs are listed for the experiments shown in Figure 5. For each construct, data are (i) relative fractional deuterium uptake in the absence or presence of stoichiometric amounts of LB-actin; and (ii) the difference in mass for each peptide peak analysed in the absence or presence of LB-actin.

**Supplementary Table S5. HDX-MS – Fig 5**

MRTF-A constructs are listed for the experiments shown in Figure 6. For each construct, data are (i) relative fractional deuterium uptake in the absence or presence of different amounts of LB-actin; and (ii) the difference in mass for each peptide peak analysed in the absence or presence of LB-actin.

**Supplementary Table S6. DNA and oligonucleotides**

Sequences of CRISPR guides, HDR templates, DNA pulldown sequences, qRT-PCR and ChIP primers.

